# Predicting Annotation Success Of Small-Molecule Tandem Mass Spectra

**DOI:** 10.64898/2026.12.16.774470

**Authors:** Wilco Nijenhuis, Kas J. Houthuijs, Marja H. Lamoree, Frederic Béen

## Abstract

Molecule retrieval and de novo structure prediction algorithms based on tandem mass spectra (MS²) play an increasingly important role in expanding the number of features that can be annotated in nontargeted analysis, yet the impact of MS² quality on annotation success remains largely underexplored. We present MScore, a machine learning model predicting whether an individual MS² spectrum will lead to a correct structural annotation. Trained on annotation outcomes rather than expert perception, it reached 72% balanced accuracy, and feature importances show that predictions are driven by the fragment distribution and mass-related properties of a spectrum rather than peak count or entropy. Applied across various datasets, MScore indicates that annotatability differs between curated spectral libraries and matrix-derived environmental nontargeted data. MScore can prioritise spectra likely to support annotation, flag data unsuited to molecule retrieval, identify the most informative collision energy, and could screen inputs for MS²-based predictive tools.

## 1 Introduction

Advances in high-resolution mass spectrometry (HRMS) have enabled broad, nontargeted detection of thousands of compounds per sample without prior knowledge of their identity, finding application in environmental contaminant monitoring, metabolomics, and exposomics^1–4^. In these workflows, compound identification relies on a set of measurable properties: the retention time (RT), precursor mass and isotopic pattern from MS¹ data, collision cross-section (CCS) from ion mobility spectrometry^5^, and the fragment ion spectrum from tandem mass spectrometry (MS²), which carries the greatest structural information content and forms the primary basis for annotation. Matching against curated spectral libraries such as MassBank EU (MBEU)^6^, MassBank of North America (MoNA)^7^ and National Institute of Standards and Technology (NIST)^8^ remains the backbone of small molecule annotation in nontargeted workflows. Beyond spectral libraries, computational tools such as SIRIUS^9^ and de novo structure prediction approaches^10^ extend annotation to compounds without reference spectra, continuing to expand the annotatable chemical space, though their reliability depends critically on the quality and diagnostic information content of the acquired MS² spectra^11,12^.

Despite these advances, the vast majority of detected compounds remain unannotated in typical nontargeted studies, with annotation rates generally being below 10%^1,3,13–15^. The quality and diagnostic information content of acquired MS² spectra is a central but underexplored driver of annotation success. Spectra influenced by electronic noise, insufficient or excessive fragmentation, or co-eluting interferences yield fragment patterns that lack the structural specificity required to distinguish a compound from chemically similar candidates, making annotation unreliable or impossible regardless of the tool applied^11^. This dependency is particularly pronounced for machine learning-based tools trained directly on MS² data, where model performance is fundamentally constrained by the quality of the spectral data on which the models are trained.

Spectral quality assessment has received considerably more attention in proteomics, where handcrafted features and deep learning methods such as SPEQ classify peptide spectra effectively by exploiting repeating fragmentation units and sequence-specific ion series^16–18^. These properties do not transfer to structurally heterogeneous small organic molecules, for which quality is instead addressed through simple, instrument-dependent, and unvalidated thresholds such as noise filters, minimum peak counts, and signal-to-noise ratios^11,19–21^. Such thresholds may remove low-intensity ions that carry structural information, or discard suitable spectra while retaining uninformative ones. Small-molecule MS quality metrics, on the other hand, have remained largely undeveloped, with a recent preprint by Bekbergenova et al.^21^ predicting MS² identifiability from MS¹ context prior to fragmentation and Codrean et al. assessing quality from the MS^2^ spectrum using a random forest (RF) classifier^11^. In the latter, labels are grounded in expert perception, leaving open the question of whether perceived quality translates to actual identification success. A data-driven, outcome-oriented approach to spectral quality assessment that can support unknown compound annotation is therefore needed.

Here we present MScore (Mass Spectral Classification of Retrieval Efficiency), an explainable, outcome-grounded model of annotatability for large-scale nontargeted workflows, particularly environmental analysis, evaluated across instrument types and acquisition conditions, with implications for downstream MS²-based applications. A binary classification framework was trained using SIRIUS-derived annotation outcomes as labels, grounding the quality criterion in the same evidence a practitioner would inspect when evaluating candidate structures^9^. Multiple machine learning approaches were compared, including gradient-boosted decision trees (XGBoost), RF, and neural networks, using calculated spectral features alongside binned fragment and neutral loss features. SHapley Additive exPlanations (SHAP) analysis^22,23^ was used to identify spectral properties driving annotation success, providing interpretability that recent deep learning-based annotation models largely lack^24^. The model was evaluated on experimental nontargeted datasets across instruments and matrices, with the aim of advancing annotation rates, guiding acquisition strategies such as collision energy (CE) selection, and ultimately improving the reliability of MS²-based tools for toxicity prediction^12,25^, molecular fingerprinting^9,26,27^, and substructure elucidation^9,10^.

## 2 Results

### 2.1 Expert versus computational quality labelling

To evaluate whether expert-perceived spectral quality translates to annotation success, SIRIUS was applied to the Codrean et al.^11^ dataset, which the authors had previously labelled by expert-defined criteria (see Methods). Of the spectra labelled as being of poor quality, 84% had the correct structure ranked first by SIRIUS. Although this dataset is small (n = 1,023 spectra), these results suggests expert-perception of quality and computational annotation outcome capture different spectral properties.

Based on these findings, an alternative computational label that captures a spectrum’s annotatability with SIRIUS, drawing on the true compound’s rank, fingerprint similarity, and explained MS² spectral intensity was used in this study (see Methods). The 18 calculated spectral features of Codrean et al.^11^ were expanded to 130 (Table S4). A correlation analysis of the expert and computational labels against these calculated spectral features showed that expert labels correlated clearly with entropy-based and intensity-distribution descriptors (Figure 1), while the computational quality label showed near-zero (|r| < 0.1) correlation with any calculated feature, indicating that expert perception tracks spectral richness rather than the structural specificity required for correct annotation. Annotation success therefore appears to depend on more complex, non-linear combinations of spectral properties intractable to human assessment.

**Figure 1:**
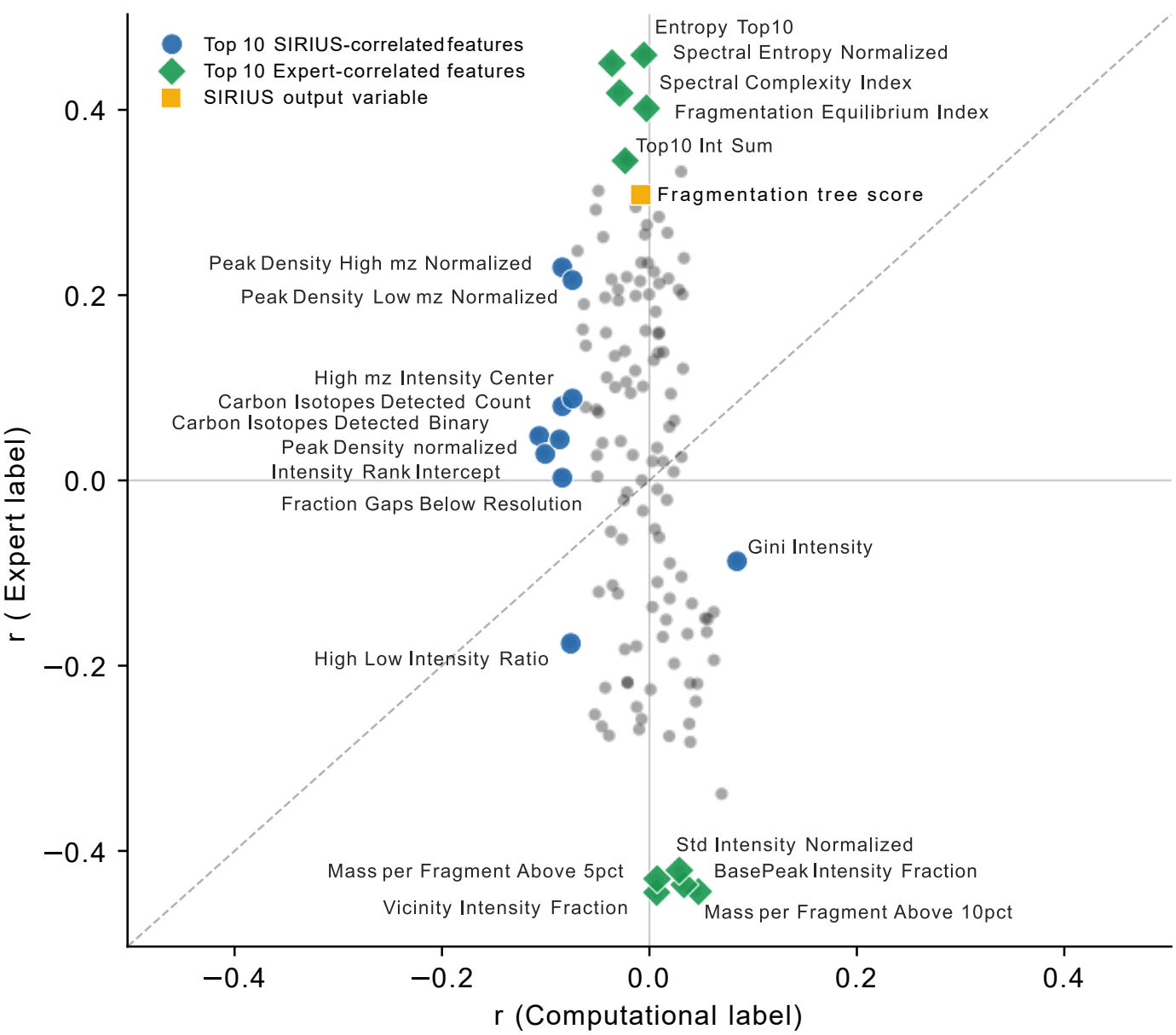
Correlation of calculated spectral features with expert versus computational quality labels. Pearson correlations r of 130 calculated spectral features with the computational quality label (x-axis) and the expert quality label (y-axis), computed on the Codrean et al.^11^ dataset (n = 1,023 spectra). The expert label is taken directly from Codrean et al.^11^, based on expert-defined quality criteria. The computational quality label was assigned as described in Methods. The fragmentation tree score, a SIRIUS output variable, is additionally shown as a distinct marker.

### 2.2 Model performances

This computational label was used as ground truth for training MScore, a binary classification model. Training and test sets (53,220 and 14,076 spectra, respectively) were split by unique InChIKey to prevent data leakage between structurally identical compounds. Full dataset composition and splitting procedure are described in Methods. Model performance was compared across feature sets (calculated spectral features, binned fragment and neutral-loss features, DreaMS embeddings^28^ and their combinations) and three machine learning approaches (Figure 2). XGBoost consistently outperformed RF and MLP architectures (Table S3). The best-performing model combined calculated spectral features with binned features at m/z resolution 0.01, achieving a test AUC of 0.801 and balanced accuracy of 0.718 (Figure S1), with closely aligned cross-validation performance (AUC 0.792) indicating stable generalisation. Calculated features alone already captured substantial predictive power (AUC 0.773), indicating that overall spectral shape and intensity distribution carry information about annotation success, while the additional gain from binned features suggests that specific, potentially diagnostic mass regions provide structural information. DreaMS embeddings underperformed calculated features as a standalone input (AUC 0.721, Figure S1), possibly because DreaMS was trained for spectral similarity and fingerprinting tasks rather than for predicting annotation outcome. The XGBoost model combining calculated and binned features was selected for SHAP-based feature importance analysis and application to additional datasets.

**Figure 2.**
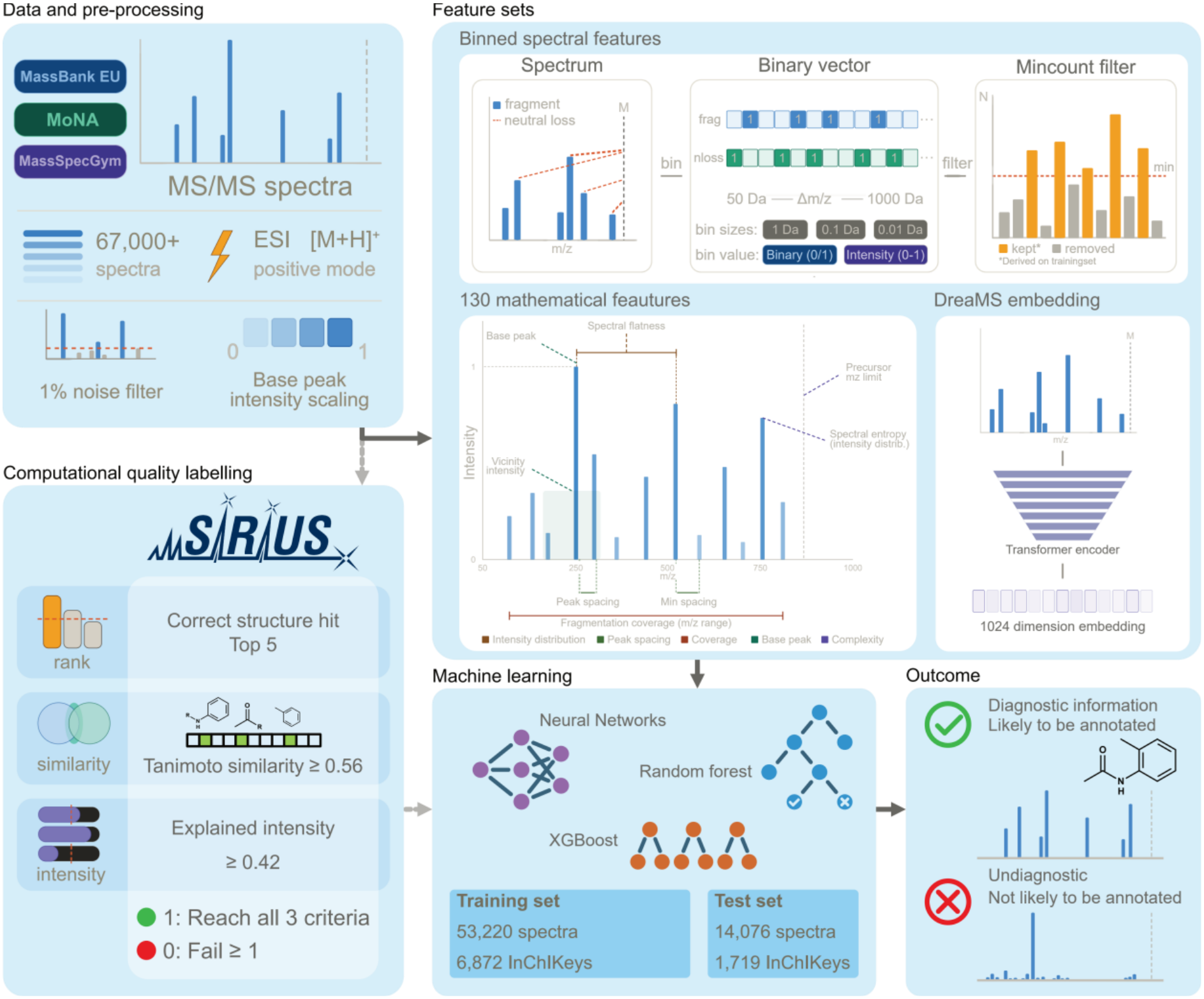
Machine learning pipeline. Raw MS² spectra are pre-processed and transformed into multiple different feature subsets. In parallel, SIRIUS annotation outcomes are used to generate a computational quality label. The feature sets and the labelling are used to train a classification model, producing a binary annotatability outcome.

### 2.3 Feature importances

To interpret model predictions, SHAP values were computed for each test-set spectrum, quantifying each feature’s contribution to the predicted annotatability score^22,23^. The most predictive features span spectral distribution and flatness measures, m/z-related properties including mean fragment mass and peak spacing, and precursor fragment relationships (full ranking and dependence plots, Figures S2 to S5). Notably, the dominant features are not peak count or entropy, which have been proposed as a quality criterion^29,30^, suggesting that annotation success is driven by specific distributional and mass-related properties rather than apparent richness or complexity.

These distributional and mass-related properties are apparent in the SHAP dependence trends (Figure 3). The model penalises spectra dominated by uniform, low-intensity noise floors, with spectral flatness of the bottom 50% being the strongest single predictor (Figure 3a). Larger ions were penalised and smaller fragments favoured, reflected in a non-linear optimum in mean m/z at 109 and heavy penalisation of higher values, though this may in part reflect a preference for smaller compounds overall, rather than fragment size specifically (Figure 3b). The same preference for lower masses appeared in the base peak m/z, which shifted to a negative contribution above m/z 173 (Figure S3). The BasePeak/Precursor m/z-ratio penalised values close to but not exactly 1, likely reflecting mass calibration error rather than genuine fragmentation quality (Figure 3c, Figure S6). Fragment spacing patterns were similarly informative, penalising implausibly small gaps between adjacent fragments (Figure 3d) and rewarding regular, evenly spaced series with at least six distinct m/z clusters (Figure 3e, Figure S3). The model favoured a moderate density of significant fragments relative to compound size, with an optimum corresponding to roughly 3 to 15 fragments for a 150 Da compound or 15 to 73 for a 300 Da one, penalising spectra with either too many or too few fragments for their precursor mass (Figure 3f).

**Figure 3.**
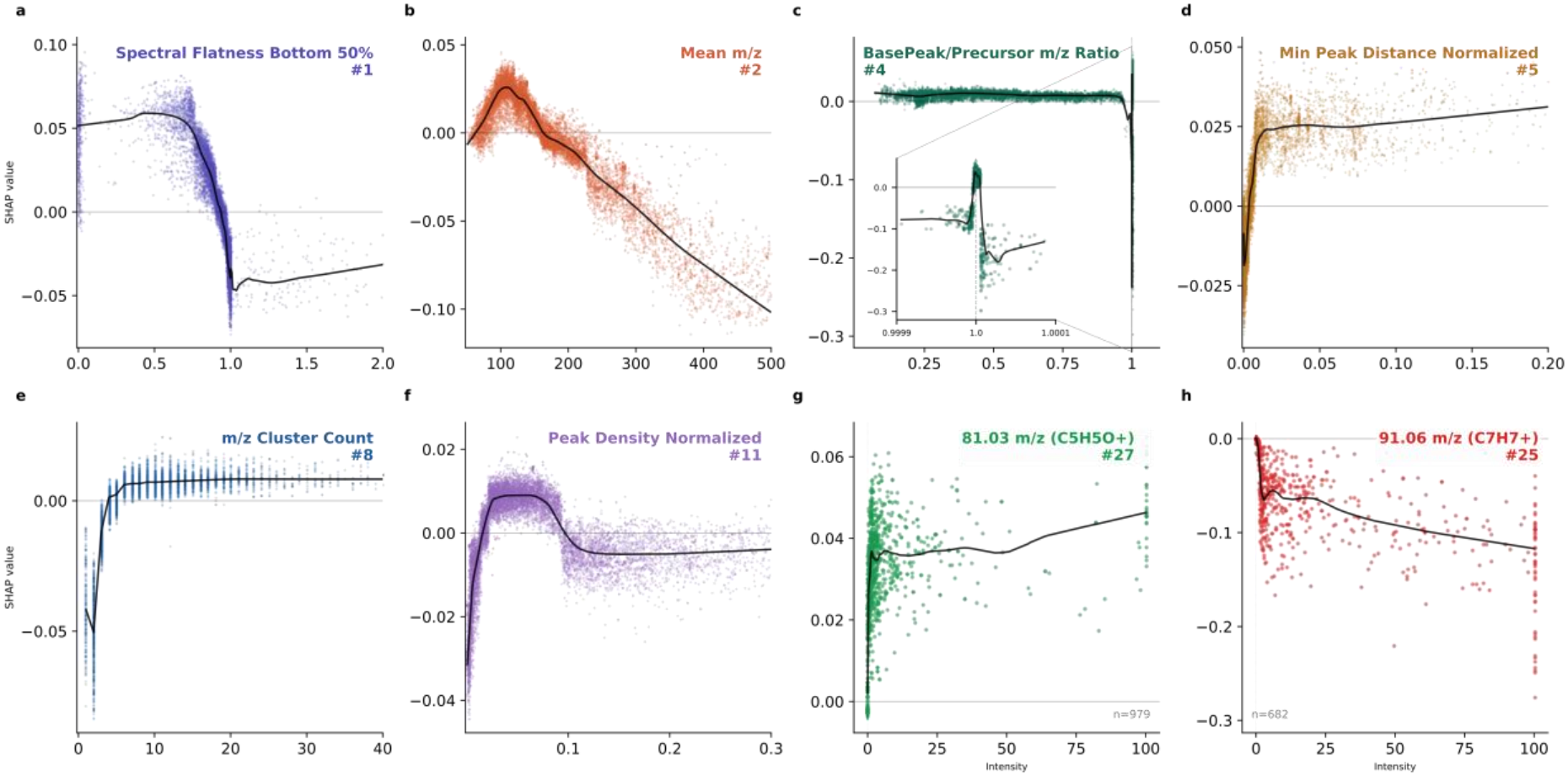
SHAP dependence plots for influential features. Positive (negative) SHAP values indicate an increase (decrease) in predicted annotatability. Panels a–f show six calculated spectral features and g-h two fragment bins (# indicates feature’s importance rank). Additional dependence plots are shown in Figures S3 and S4 (calculated features) and S5 (binned features), respectively. A LOWESS-smoothed trend line is overlaid on each panel to visualise the overall relationship between feature value and SHAP contribution.

Beyond these spectral-level characteristics, predicted quality was also shaped by the diagnostic character of individual fragment bins, whose chemical identity determined the direction of a bin’s contribution, while its intensity determined the magnitude. Absent bins contributed zero SHAP value across all features, while presence drove a positive or negative contribution that intensity then amplified, illustrated by C_5_H_5_O^+^ (m/z 81.03, Figure 3g), a heteroatom-containing fragment whose substitution pattern confers greater diagnostic value, in contrast to generic hydrocarbon fragments such as the tropylium cation (Figure 3h), which carry comparatively little structural specificity. Neutral-loss features followed the same pattern but were less consistently diagnostic and ranked lower in global SHAP importance (Figure S5b). Bin assignments are listed in Tables S1 and S2.

### 2.4 Annotation success and collision energy

To examine the relationship between CE and predicted annotatability, the model was applied to the Codrean et al.^11^ dataset, comprising 1,023 MS² spectra of 162 environmentally relevant compounds acquired at seven collision energies on an Orbitrap Fusion instrument. Predicted annotatability followed an inverted U-shaped pattern across the whole dataset, with CEs 35–65 eV producing the highest proportion of spectra above the classification threshold, identifying this range as the optimal average fragmentation window (Figure 4a). The optimal CE nonetheless depends on molecular structure and cannot be generalised from population-level trends alone. Individual compounds diverged substantially, some showing consistently high or low predicted annotatability regardless of CE and others showing a clear compound-specific optimum (Figure 4a). This reinforces the value of a spectrum-specific quality assessment over fixed acquisition heuristics.

**Figure 4.**
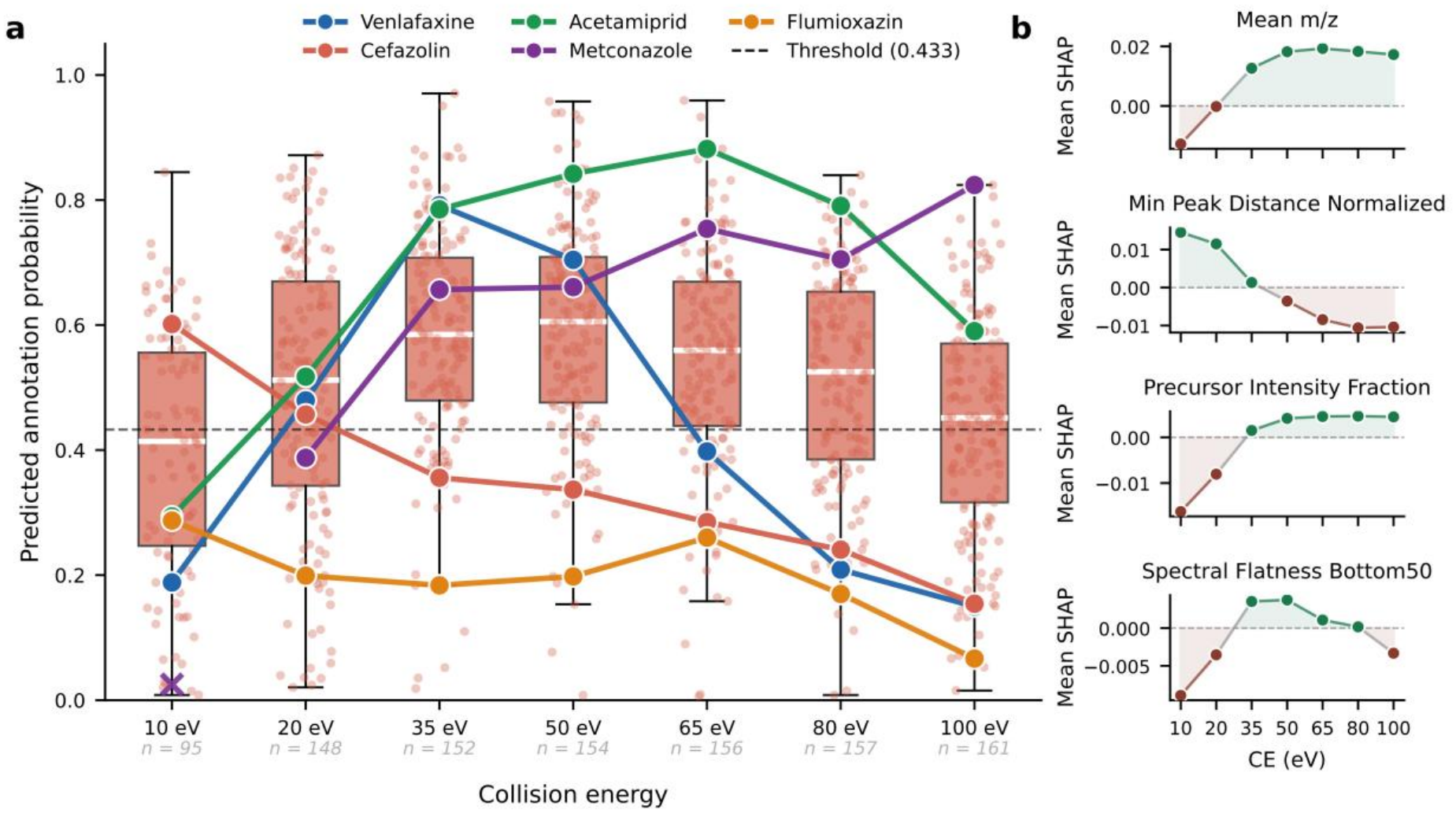
Predicted annotatability score across collision energy (CE) and mean SHAP dependence of key features. (a) Distribution of predicted annotatability score on 162 standards of environmental contaminants from Codrean et al.^11^ at each CE (n = 1,023 spectra), with the dashed line indicating the XGBoost model’s binary threshold at 0.433. Coloured trend lines overlay the corresponding probability distribution of five representative compounds across the CE series. A number of spectra were excluded due to an insufficient number of fragments. (b) Mean SHAP value of four representative calculated spectral features as a function of CE, with positive values being a favourable characteristic and negative values being unfavourable.

As shown in Figure 4b, mean m/z, precursor intensity fraction, minimum peak distance normalised, and spectral flatness of the bottom 50% of peaks all followed CE-dependent trends consistent with the calculated feature analysis above, with mean m/z showing the strongest effect, very negative at low CE and strongly positive at high CE. These results confirm the model can identify the most diagnostic spectrum among measurements of the same compound acquired at varying collision energies.

### 2.5 Application to experimental data

To assess applicability beyond the training and test sets, predicted annotatability scores were computed for additional datasets ranging from MS^2^ libraries and reference standards to spectra recorded during nontargeted analysis of environmental samples, acquired across three instrument platforms (QTOF, timsTOF and Orbitrap) (full dataset descriptions in Table S5). All datasets were subjected to the same preprocessing pipeline as the training data (see Methods).

The number of spectra scored above the predicted annotatability score threshold varied substantially by dataset type, reflecting the acquisition conditions each represents. Spectral libraries and the held-out test set spanned the full range of predicted annotatability scores, as expected given their diversity in acquisition conditions and compound classes (Figure 5). Measured reference standards yielded the highest proportion of spectra passing the threshold overall, consistent with their controlled acquisition conditions and absence of matrix interference. Experimental nontargeted datasets showed a dramatic reduction, with only 8–18% of spectra above the annotatability threshold, suggesting that matrix complexity negatively influences spectral quality in real-world data, consistent with the two “cleanest” matrix datasets (tap water and plastic leachates in ultrapure water) scoring measurably higher than supposedly “more complex” matrices (stormwater and transformation products).

**Figure 5:**
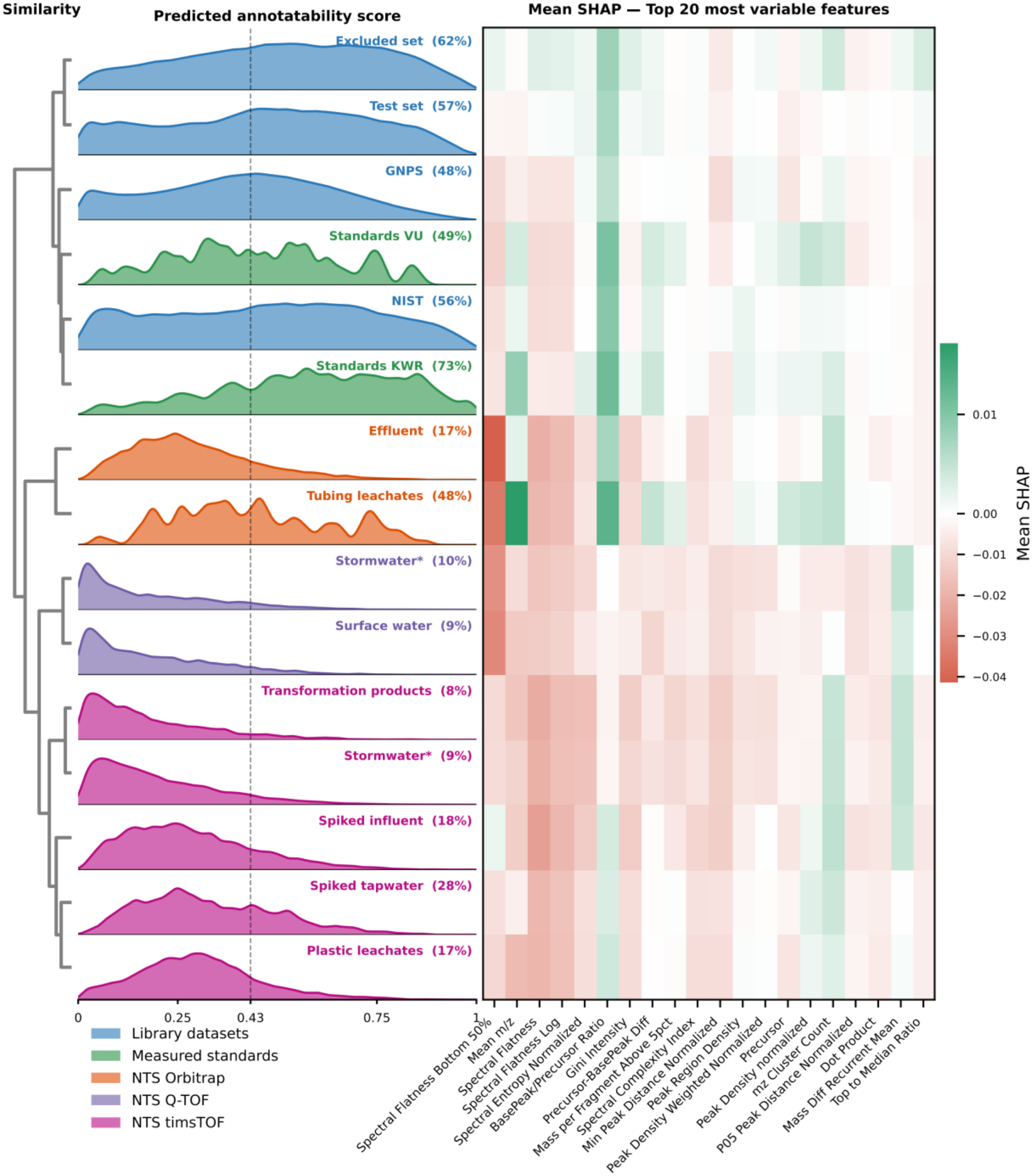
Predicted annotatability score distributions and dataset-level SHAP feature signatures. Hierarchical clustering (left) of datasets using mean SHAP values of calculated spectral features. The ridgeline panel (centre) shows the full distribution of predicted annotatability score per dataset, with the dashed line marking the classification threshold and the percentage indicating the fraction of spectra above it. The heatmap (right) shows the mean SHAP value per dataset for the 20 calculated spectral features with the highest variance across datasets. Red indicates a positive contribution to the annotatability score, blue a negative one. Rows are ordered by the dendrogram, aligning each dataset’s feature-driver profile with its corresponding probability distribution. *The stormwater samples were measured on both QTOF and timsTOF instruments.

Hierarchical clustering of mean SHAP values per-dataset confirmed this separation and revealed how datasets group by relevant spectral features, rather than by proportion of spectra passing the threshold alone (Figure 5). Library and measured standard datasets clustered together regardless of origin, confirming that the instruments used can generate library-comparable spectra under favourable conditions (i.e., neat standard injections). Environmental datasets formed a distinct cluster, driven predominantly by spectral flatness, entropy, and peak region density, consistent with matrix-related noise. Within this cluster, instrument platform contributed a further grouping. Spectral flatness of the bottom 50% of peaks, reflecting noise-like rather than genuine low-intensity structure, contributed most negatively for Orbitrap- and QTOF-acquired datasets.

In addition to spectral characteristics, instrument sensitivity determined the number of usable spectra each platform yielded. The same stormwater sample set measured on both an LC-QTOF and an LC-timsTOF instrument showed a near-identical proportion of spectra passing the threshold (∼10%), but the timsTOF dataset contained substantially more spectra (16,626 vs. 3,626), reflecting its greater sensitivity and additional separation dimension. MS¹ precursor intensity correlated weakly but significantly with predicted annotatability score in both datasets, explaining 14% and 10% of variance for QTOF and timsTOF respectively (Figure S7), confirming that signal abundance contributes to, but does not determine spectral quality alone.

## 3 Discussion

This study developed an outcome-grounded machine learning model that predicts whether an MS² spectrum contains sufficient diagnostic information for successful structural annotation, trained directly on SIRIUS annotation outcomes rather than on expert visual perception. The model combined calculated spectral features capturing overall distribution and shape with binned fragment and neutral loss features capturing the presence of specific, potentially diagnostic mass regions. This approach proved effective and interpretable, allowing predictions to be traced to specific spectral characteristics rather than treated as the output of a black-box classifier.

Expert-based and computational quality assessment were driven by fundamentally different, unrelated spectral properties. SIRIUS was used to automate this assessment at scale, and more importantly, to ground it directly in annotation outcome rather than in the subjective visual appearance of a spectrum. SHAP dependence trends across calculated and binned features were chemically coherent on both training and test library data, indicating that the model captures genuine spectral determinants of annotation success rather than dataset-specific artefacts, supporting its application beyond the test set.

At the level of individual compounds, the model identified the collision energy resulting in the most diagnostic spectrum, resolving optima that a fixed acquisition heuristic would miss. This demonstrates that spectral quality is not solely a property of the compound or matrix but is also shaped by acquisition conditions that can be optimised. Since predictions vary meaningfully between spectra of the same compound acquired under different conditions, the model is not simply learning to recognise which compound produced a given spectrum, which may also explain why DreaMS embeddings^28^, trained for spectral similarity rather than quality, underperformed compared with the features used here. This has direct practical value, with direct relevance for spectral library curation and stepped CE acquisition strategies^31^. Because the underlying calculated features are computable in milliseconds, the model could support real-time or pooled-sample reinjection strategies, as previously demonstrated in proteomics^32^, maximising the diagnostic value of MS² data for downstream tools, with broader implications for cross-platform comparability^33^.

The outcome-based label, defined by the three SIRIUS criteria, is nonetheless subject to two limitations. First, it may not fully separate genuine spectral quality from structural competition unrelated to the spectrum. The three-criteria rule can favour compounds inherently easy to distinguish from other potential candidates compared to isomer-rich compounds, since these might not be ranked among the top candidates, although they retain high structural similarity to the correct answer. This limitation could in future be addressed directly by incorporating fragment-level ambiguity measures such as the Fragment Ambiguity Score from Turkina et al.^34^. Second, binned features carry a coverage limitation of their own. Fragment and neutral loss bins were retained only if they met a minimum occurrence count in the training data, so rare fragments from underrepresented chemical space lack a corresponding feature regardless of their true diagnostic value.

Applying the model to in-house experimental data confirmed that library and standard spectra, regardless of instrument, achieve comparable quality when acquired under favourable conditions, while real matrix-containing samples exhibiting interference, co-elution, and trace-level concentrations substantially degrade annotatability. This has broader consequences for the field. The observed annotatable range of 8 to 18% is somewhat higher than the commonly cited experimental annotation rate of up to 10%^1,3,13–15^. Some divergence between the two is expected, since the predicted annotatability score is a model-based prediction, whereas the literature values are observed annotation rates, which depend on additional factors including search algorithm performance, curation effort, and library coverage. Nonetheless, the size of this gap suggests that the limited number of annotations reported in the literature is not solely driven by the lack of reference spectra in libraries, but also by the quality of the acquired data itself, meaning that enhancing data quality, either during acquisition or during post-processing, could help increase the number of features that can be potentially annotated.

These findings come with three further considerations for future applications and improvements. First, a low predicted annotatability score does not necessarily reflect a quality problem. In fact, a low score can also mark a genuine limit of MS²-based annotation, in particular for compounds that fragment into non-specific ions shared across many structural classes, which would require complementary information such as CCS or RT to support their structural elucidation^35^. Second, part of the observed gap between library and real-world data may reflect the curation that library entries typically undergo prior to deposition, which selects for higher-quality spectra, rather than acquisition conditions alone. Third, while the score is directly applicable as a (pre)processing filter, it may also guide the improvement of poor-quality spectra, for example through targeted post-processing, which remains to be explored.

Beyond annotation, MScore can be used as an upstream filter for MS²-based tools such as toxicity prediction^12,25^, concentration estimation^36^, molecular fingerprinting^9,26,27^, and substructure elucidation^9,10^. These tools take fragmentation patterns as direct input, and filtering on predicted annotatability before applying or training them could reduce confident but structurally unreliable predictions. Future work could extend this framework by incorporating explicit measures of structural uniqueness into the label definition, systematically evaluating acquisition parameters using the score as an optimisation objective, and extending the approach to other complex matrices and negative ionisation mode.

## 4 Methods

All data processing was done using Python version 3.12.7, and MScore is available at https://git.vu.nl/chem-data/mscore. SIRIUS version 6.3.3 was used for all annotation tasks. All Python and SIRIUS processing was done on a workstation with a 16-core AMD Ryzen 9 7950X CPU at 4.50 GHz with 64 GB RAM.

### 4.1 Dataset

Three spectral datasets were used for model development: MassBank EU (MBEU) v2025.10^6^, MassBank of North America (MoNA) LC-MS/MS Positive Mode (downloaded 12/03/2026)^7^, and MassSpecGym v1.3.1^37^.

For all datasets, a shared preprocessing pipeline was applied: spectra were filtered to retain only ESI positive mode MS² data acquired on high-resolution instruments (QTOF, ITFT, QFT, ITTOF) with an [M+H]^+^ adduct and a precursor mass of m/z 1000 or below. Intensities were normalised to the base peak. A 1% relative intensity noise filter was applied, fragments below m/z 50 and above precursor mass plus m/z 0.3 were removed, and only spectra retaining at least three fragments after filtering were kept. To prevent data leakage with SIRIUS’s internal training data, all spectra corresponding to InChIKeys present in the SIRIUS positive mode training structures^38^ were excluded for training and testing. Throughout this paper, InChIKey comparisons use only the first 14 characters, since tandem mass spectrometry generally cannot differentiate stereoisomers.

MBEU spectra were additionally required to have an InChIKey present in the record, resulting in 26,121 spectra. MoNA spectra were additionally required to report a confidence level of ‘level 1’ or ‘standard compound’ (or a variation thereof), resulting in 22,363 spectra. MassSpecGym ^37^ is a curated benchmark dataset that incorporates spectra from multiple sources including MBEU and MoNA. Spectra were therefore retained only if their InChIKey was absent from both the MBEU and MoNA combined set to prevent compound-level overlap, and present in PubChemLite^39^, a curated subset of PubChem prioritising environmentally and biologically relevant compounds, ensuring that the MassSpecGym contribution remained within the chemical space relevant to environmental nontargeted applications. This resulted in 18,812 spectra. The three datasets were combined into a final dataset of 67,296 spectra representing 8,591 unique InChIKeys.

### 4.2 Feature engineering

Calculated spectral features were obtained from each MS² spectrum, following a similar approach to the mathematical feature set introduced by Codrean et al.^11^ for environmentally relevant compounds, but substantially extended in both scale and scope. A key limitation of the original feature set is that fragment m/z values were normalised to the precursor mass, collapsing absolute m/z information that may be structurally informative in high-resolution data. The feature set was therefore expanded from the original 18 features to 153 descriptors in total, incorporating non-normalised m/z variants alongside the normalised equivalents and a broad range of additional spectral descriptors not included in the original work, capturing intensity distribution and evenness, spectral entropy and complexity, fragment spacing and m/z distribution, fragmentation balance relative to precursor mass, recurring mass differences and isotopic patterns, and the relationship between precursor and fragment ions. Features with a correlation above 0.95 were identified, and one member of each correlated pair was removed, reducing the final feature set to 130 descriptors. A complete overview of all feature definitions and formulas is provided in the SI.

In addition to the calculated spectral features, fragment ion and neutral loss information was retained directly by binning across three m/z resolutions: 1, 0.1, and 0.01. For fragment ions, two representations were calculated: a binary presence vector (frag), indicating whether any fragment falls within a given bin, and an intensity-weighted vector (frag_int), storing the intensity of the most abundant fragment within each bin. Neutral losses were calculated by subtracting each fragment mass from the precursor mass and binned at the same three resolutions, yielding a binary presence vector only. To remove uninformative and sparsely populated bins, only those present in at least 50 spectra across the training dataset were retained. After filtering, the number of retained bins at m/z 1, 0.1, and 0.01 resolution were 764, 5,765, and 10,261 respectively for fragment features, and 814, 6,436, and 10,034 for neutral loss features.

All spectra were additionally embedded using Deep Representations Empowering the Annotation of Mass Spectra (DreaMS)^28^, a transformer-based neural network pretrained on millions of unannotated MS² spectra. The pretrained model was applied in its published form without task-specific fine-tuning for annotation quality prediction, following the inference procedure described in the original publication. Each spectrum was transformed into a 1,024-dimensional dense embedding vector capturing learned spectral representations. The calculated spectral features, binned feature sets, and DreaMS embeddings were all used as independent feature sets and in combination. This allows the contribution of each feature type to annotation prediction to be assessed individually and in the context of combined representations.

### 4.3 Computational label and predicted annotatability score

Expert-based spectral quality criteria reflect human perception of spectral richness and cleanliness rather than the specific fragment patterns required for correct structural identification by computational annotation tools. To ground quality labels directly in annotation outcome, SIRIUS was used to annotate all spectra in the combined dataset described in Section 4.1. Full SIRIUS configuration details are provided in Method S1.

Binary quality labels were assigned based on three SIRIUS output descriptors reflecting how a practitioner would typically evaluate a SIRIUS annotation: candidate rank, capturing whether the correct structure is retrieved within the candidates a practitioner would realistically inspect; explained intensity, capturing the proportion of spectral signal accounted for by the predicted fragmentation tree and serving as a proxy for fragmentation quality and noise; and Tanimoto similarity to the true molecular fingerprint, directly measuring structural annotation accuracy and setting a lower boundary for what constitutes a successful identification. Grounding the label in these outcome-based metrics ties it directly to whether a spectrum leads to correct structural annotation, rather than to how informative it appears to a human observer. Thresholds for explained intensity and Tanimoto similarity were set at the 5th percentile of the respective metrics computed across all rank 1 candidate matches in the dataset. This approach ensures that positive labels are restricted to spectra performing clearly above the lower bound of confidently identified compounds, avoiding arbitrary fixed cutoffs while anchoring thresholds to the empirical distribution of annotation success in the training data. The rank threshold was selected to reflect standard practitioner behaviour, where the top 5 candidate structures would typically be inspected. A spectrum was labelled as likely to yield a correct structural annotation (hereafter annotatable) if all three conditions were met simultaneously: correct candidate rank ≤ 5, explained intensity ≥ 0.42, and Tanimoto similarity ≥ 0.56. Of the 67,296 spectra, 32,240 (48%) received a positive label, yielding a well-balanced binary classification dataset.

The output of all trained classifiers is a continuous value between 0 and 1, referred to throughout this work as the predicted annotatability score. Higher scores indicate that a spectrum is more likely to meet the SIRIUS-derived annotation success criteria. Because no probability calibration was applied to the model outputs, the score should be interpreted as a relative measure of suitability for structural annotation rather than as a calibrated probability. Spectra with a predicted annotatability score above the classification threshold are considered likely to yield a correct structural annotation and are hence considered to contain sufficient diagnostic information for reliable structural assignment and downstream MS²-based applications.

### 4.4 Model training

The dataset contained multiple spectra per compound, as the same InChIKey may correspond to spectra acquired across different instruments, ionisation conditions, and CE settings, resulting in spectra that range from near-identical to substantially different in their fragmentation patterns. Stereoisomers sharing the first 14 characters of their InChIKey were treated as identical compounds, as tandem mass spectrometry generally cannot distinguish them. To prevent data leakage, the dataset was split 80/20 into training and test sets based on unique InChIKey, ensuring that all spectra of the same compound were assigned exclusively to either set. The test set was held out as a fixed separate file prior to any model development, and was verified to have comparable binary label distributions and precursor mass ranges relative to the training set, yielding a training set of 53,220 spectra and a test set of 14,076 spectra. The same grouping principle was applied during cross-validation. Bin masks derived from the training set were applied identically to the test set, ensuring that only bins observed with sufficient frequency during training were retained for evaluation.

Three model architectures were evaluated: RF, XGBoost, and multilayer perceptron neural networks (MLP). RF and XGBoost were selected as tree-based models that have demonstrated strong performance on tabular spectral data in mass spectrometry applications, are robust to feature scale differences, and handle sparse high-dimensional feature sets efficiently^40^. XGBoost was included for its computational efficiency with the high-dimensional binned feature matrices and its demonstrated performance advantage over RF on large tabular datasets^41^. MLP networks were included to assess whether a learned dense representation through continuous latent layers could capture spectral patterns not effectively modelled by tree-based feature partitioning, following their widespread application in spectral classification tasks ^40,41^. Each architecture was trained across multiple feature set combinations: calculated spectral features, DreaMS embeddings, binned neutral loss features and binned fragment features (binary and intensity-weighted variants), and combinations thereof. Fixed hyperparameters were used for RF and XGBoost across all feature set combinations to enable direct comparison. Hyperparameter optimisation was subsequently performed for the two best-performing XGBoost configurations, as described in the Method S2.

Model performance was estimated using 10-fold cross-validation, with folds defined by unique InChIKey to maintain compound-level separation identical to the train/test split, ensuring that spectra from the same compound were never split across training and validation folds. The classification threshold was optimised per fold using the Youden J statistic, defined as J = TPR – FPR, where the threshold maximising J was selected from the full Receiver Operating Characteristic (ROC) curve. The mean threshold across all ten folds was then applied to evaluate the final model on the held-out test set. The final model for each configuration was trained on the complete training set using the mean cross-validation threshold. ROC-AUC, balanced accuracy, precision, recall, F1 score, and specificity were reported for both cross-validation and test set evaluation to confirm the absence of overfitting (Table S3).

### 4.5 Feature importances

SHAP values were computed using TreeExplainer^22,23^ with a background reference distribution of 10,000 randomly sampled training spectra, used to establish the expected model output baseline. Each SHAP value represents the contribution of a single feature to the predicted annotatability score for one spectrum relative to this baseline, with positive values indicating an increase in the predicted annotatability score. Values were computed for all spectra in the held-out test set and up to 10,000 spectra per experimental dataset, to characterise feature contributions across both the full test distribution and external datasets. Features were ranked by mean absolute SHAP value across the test set. Tentative elemental compositions were assigned to binned fragment and neutral loss features by matching bin masses to probable molecular formulas using ChemCalc^42^, with assignments and mass errors reported in Tables S1 and S2.

### 4.6 Applications to real samples

The trained models were applied to a range of additional spectral datasets spanning library, reference standard, and experimental nontargeted contexts, to assess practical applicability beyond the training and test sets. Library and reference standard datasets included NIST^8^, GNPS^43^, the subset of MBEU and MoNA spectra excluded from training due to overlap with SIRIUS training structures, and the Codrean et al.^11^ dataset of measured reference standards. Experimental nontargeted datasets were acquired on LC-QTOF (Bruker Compact), LC-TIMS-QTOF (Bruker timsTOF Pro 2) and LC-Orbitrap (Orbitrap Tribrid Fusion, Thermo Fisher Scientific) instruments, from matrices including tap water, surface water, pristine plastic leachates in ultrapure water and wastewater. A full description of each dataset, including instrument platform, matrix and number of spectra is provided in Table S5.

All datasets were pre-processed using the pipeline described in Section 4.1 and Section 4.2, with bins selected during training applied consistently. For experimental datasets, spectra outside the chromatographic gradient were additionally excluded. For the Codrean et al. dataset specifically, spectra acquired in negative ionisation mode (n = 266) were excluded prior to analysis, as the trained model was developed exclusively on ESI positive-mode data.

## Data availability

All spectral libraries used for model training (MBEU, MoNA and MassSpecGym) are publicly available, as is GNPS. NIST Tandem Mass Spectral Library, 2023 release (NIST23), is commercially available and can be purchased from multiple vendors. Additional external datasets used for model evaluation are not publicly available.

## Code availability

MScore is available at https://git.vu.nl/chem-data/mscore. MScore can be applied to user-provided MS² spectra in MGF format, generating predicted annotatability scores and binary outputs. The code used to develop and train the model is included in the same repository. Additional code and raw data are available upon reasonable request.

## Acknowledgements

The authors thank Nienke Meekel, Ingrida Bagdonaite and Maria J. Margalef from Vrije Universiteit Amsterdam and Ludovica Botta from Università degli Studi dell’Insubria for providing their MS^2^ spectra datasets as nontargeted datasets.

## Author contributions

W.N. designed the study, developed the model, performed the data analysis and wrote the manuscript.

K.J.H. contributed to conceptualisation, supervised the project and reviewed the manuscript.

M.H.L. supervised the project and reviewed the manuscript.

F.B. conceived the research project, contributed to conceptualisation, supervised the project and reviewed the manuscript.

## Additional information

Supplementary information: 1 file

