## Supplementary information for "Predicting Annotation Success Of Small-Molecule Tandem Mass Spectra"

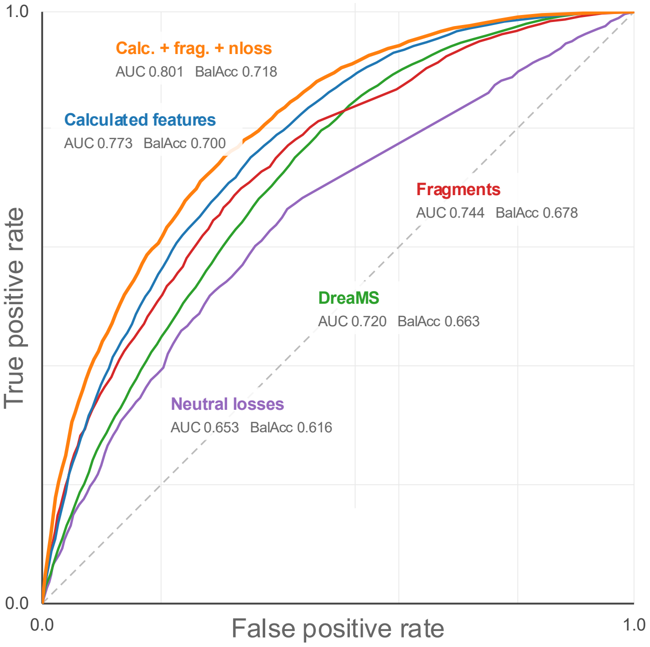


***Figure S1. ROC curves of XGBoost models trained on different feature subsets.*** *Curves compare models trained on calculated spectral features, binned fragment features, binned neutral loss features, DreaMS embeddings, and combinations, evaluated on the held-out test set. AUC and balanced accuracy (BalAcc) are reported per model.*

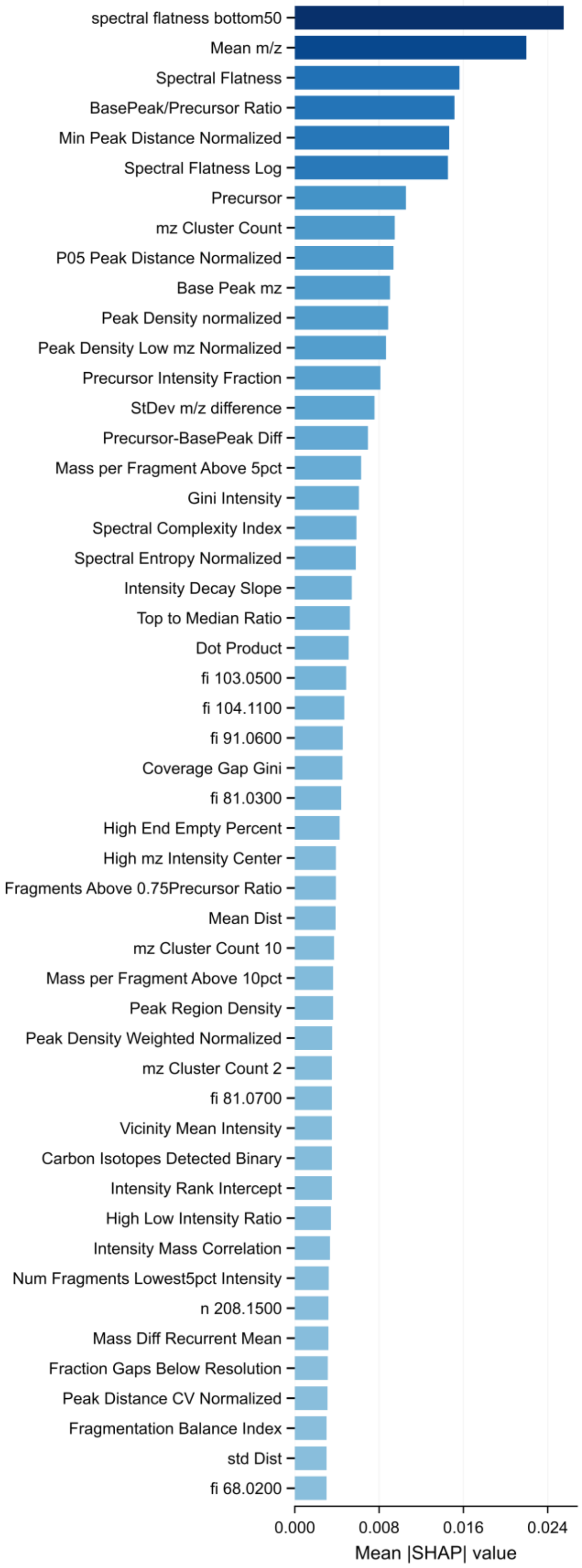


***Figure S2. Top 50 most important features by mean SHAP value.*** *Features are ranked by mean absolute SHAP value across the test set, from the XGBoost model trained on calculated spectral features, binned fragment features, and binned neutral loss features.*

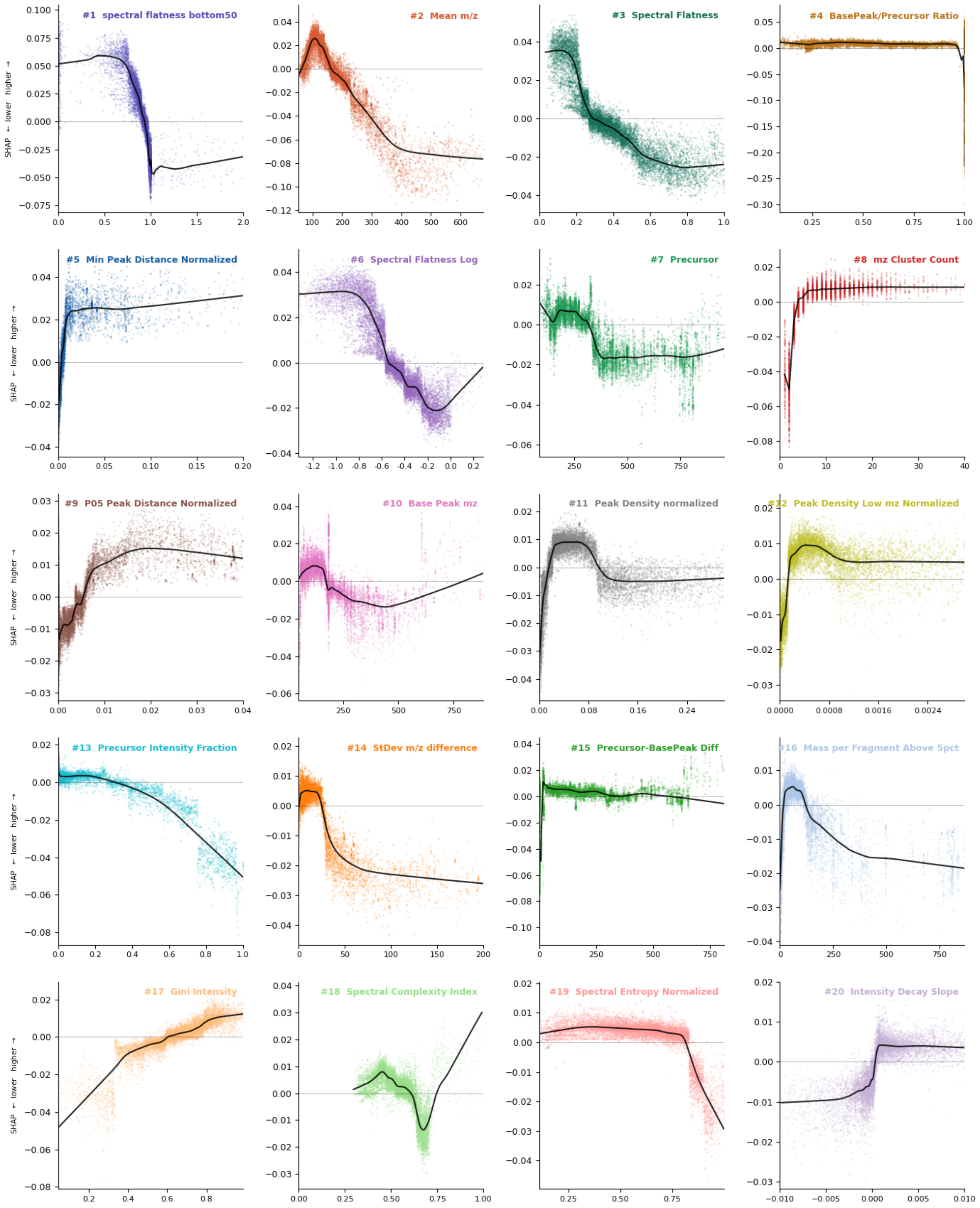


***Figure S3. SHAP dependence plots for the top 20 ranked calculated spectral features (extension of Figure 3).*** *Each panel shows the SHAP value (y-axis) as a function of feature value (x-axis) across the test-set spectra, ordered by mean absolute SHAP importance.*

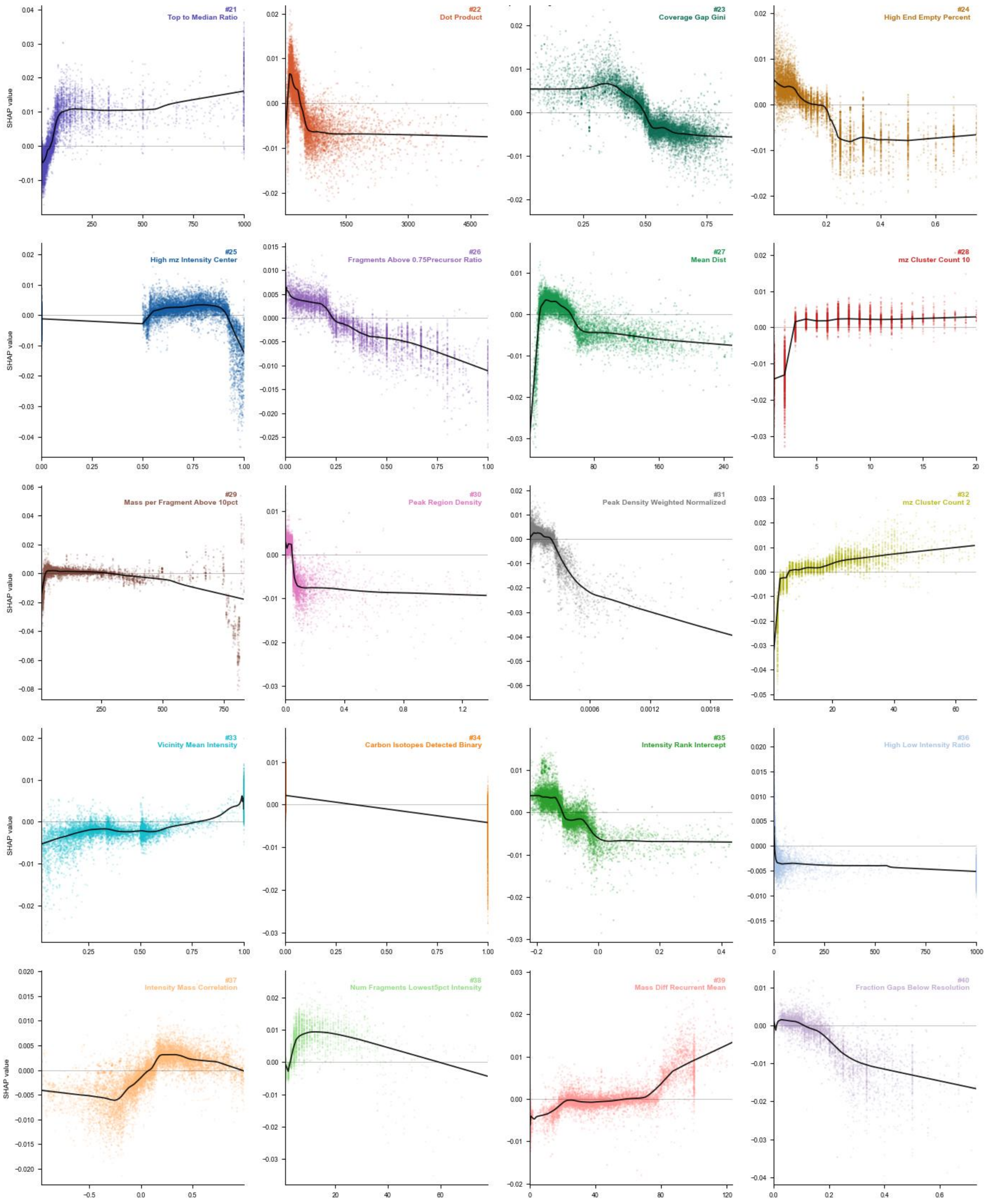


***Figure S4. SHAP dependence plots for 21-40 ranked calculated spectral features (extension of Figure 3).*** *Each panel shows the SHAP value (y-axis) as a function of feature value (x-axis) across the sampled test-set spectra, ordered by mean absolute SHAP importance.*

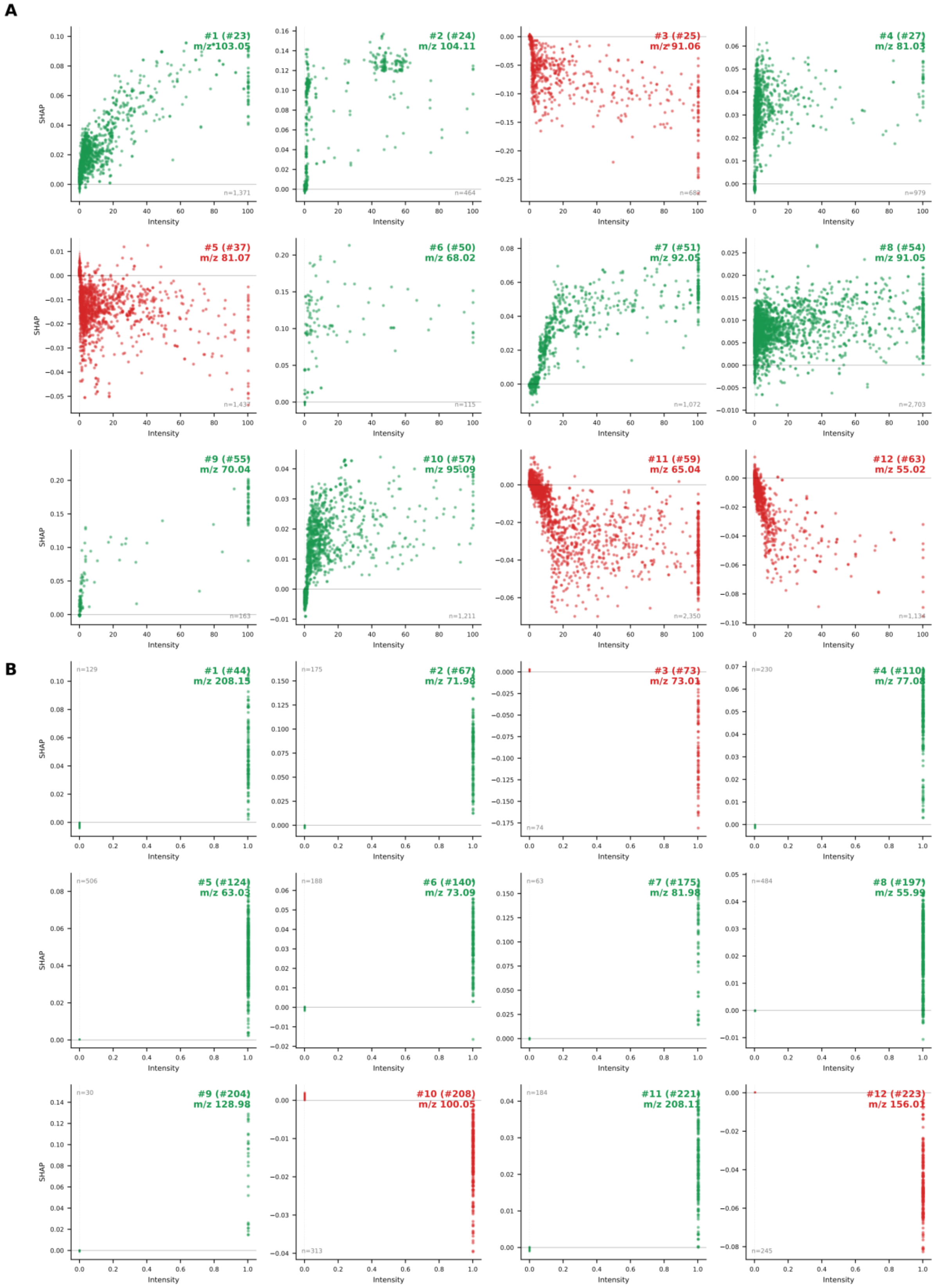


***Figure S5. SHAP dependence plots for binned fragment and neutral loss features.*** *The direction highlights whether the presence of each mass is associated with a positive or negative contribution to the predicted annotatability score. (A) Top 12 most important binned fragment features. (B) Top 12 most important binned neutral loss features.*

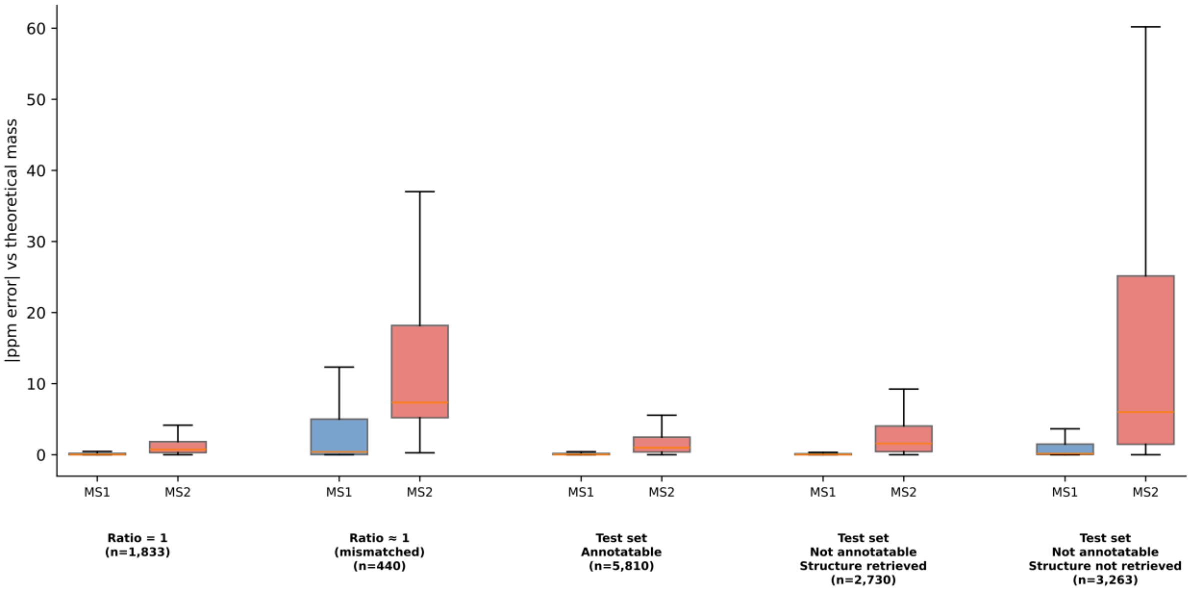


***Figure S6. Mass error is elevated for mismatched base peak ratios and for structures SIRIUS never retrieved.*** *Absolute mass error (ppm) of the $MS^1$ precursor (blue) and the $MS^2$ precursor-region peak (red) against the theoretical monoisotopic $[M+H]^+$ mass of the assigned molecular formula. The $MS^2$ peak was the peak within ±0.2 Da of the recorded precursor mass with at least 5% relative intensity, and spectra without one were excluded from the $MS^2$ comparison. Test-set spectra were grouped by the BasePeak/Precursor m/z-ratio feature (ratio 0.9999 to 1.0001, Figure 3c) and its SHAP value, into Ratio = 1 (above −0.03, n = 1,833) and Ratio ≈ 1, mismatched (below −0.03, n = 440), and by computational label into annotatable (n = 5,810), not annotatable with the correct structure retrieved among the SIRIUS candidates (n = 2,730) and not annotatable with the correct structure not retrieved (n = 3,263). Boxes show the interquartile range and orange lines the median.*

*A large number of spectra contain their precursor ion in the $MS^2$ spectrum, but not as the base peak. The two ratio groups were restricted to the zoomed region of the SHAP dependence plot of this feature, within which the base peak is effectively the precursor itself, and the mismatched group is the subgroup driving its strongest negative contributions. Mass error was markedly elevated in both $MS^1$ and $MS^2$ for Ratio ≈ 1, mismatched, and low for Ratio = 1, annotatable spectra and not annotatable spectra with the correct structure retrieved, consistent with these being identifiable by SIRIUS. Not annotatable spectra with the correct structure not retrieved showed elevated mass error, most clearly in $MS^2$, comparable to the mismatched group, suggesting that mass calibration error contributes to a subset of complete annotation failures.*

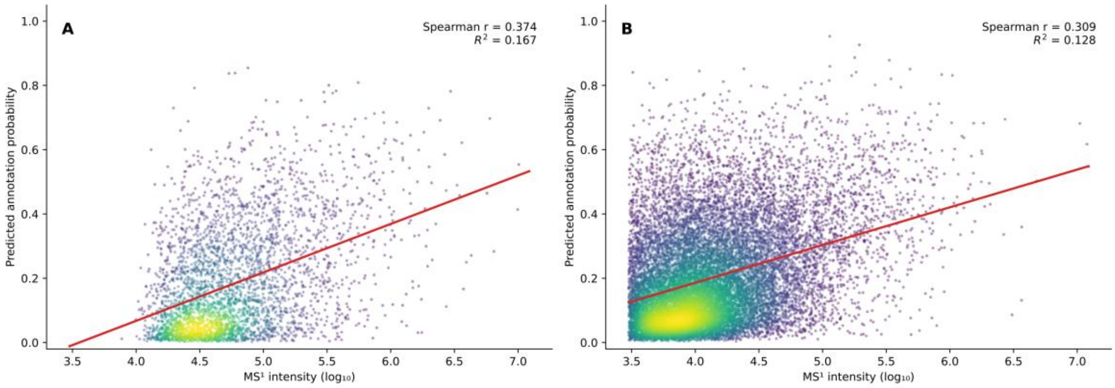


***Figure S7. $MS^1$ precursor intensity relation to predicted annotatability score.*** *Identical stormwater samples measured on a Q-TOF (A) and a TIMS-TOF (B).*

***Table S1: Monoisotopic mass assignments for top 50 ranked binned fragment features.*** *Assignments are tentative and based on mass alone, calculated using ChemCalc*[1]*. Multiple candidate formulas may exist at a given nominal mass, assignments should not be interpreted as confirmed structural identifications.*

| Rank | Global rank | m/z | Mean \|SHAP\| | Direction | Present (n) | Formula | Exact Da | Δ mDa |
|---|---|---|---|---|---|---|---|---|
| **1** | 23 | 103.05 | 0.00484 | positive | 1371 | C8H7+ | 103.0542 | -4.2 |
| **2** | 24 | 104.11 | 0.00468 | positive | 464 | C5H14NO+ | 104.1070 | 3 |
| **3** | 25 | 91.06 | 0.00453 | negative | 682 | C7H7+ | 91.0542 | 5.8 |
| **4** | 27 | 81.03 | 0.00438 | positive | 979 | C5H5O+ | 81.0335 | -3.5 |
| **5** | 37 | 81.07 | 0.00349 | negative | 1437 | C6H9+ | 81.0699 | 0.1 |
| **6** | 50 | 68.02 | 0.00298 | positive | 115 | C2H2N3+ | 68.0249 | -4.3 |
| **7** | 51 | 92.05 | 0.00297 | positive | 1072 | C6H6N+ | 92.0495 | 0.5 |
| **8** | 54 | 91.05 | 0.00290 | positive | 2703 | C7H7+ | 91.0542 | -4.2 |
| **9** | 55 | 70.04 | 0.00290 | positive | 163 | C4H6O+ | 70.0413 | -1.3 |
| **10** | 57 | 95.09 | 0.00281 | positive | 1211 | C7H11+ | 95.0855 | 4.5 |
| **11** | 59 | 65.04 | 0.00278 | negative | 2350 | C5H5+ | 65.0386 | 1.4 |
| **12** | 63 | 55.02 | 0.00267 | negative | 1134 | C3H3O+ | 55.0178 | 2.2 |
| **13** | 65 | 54.04 | 0.00260 | negative | 112 | C4H6+ | 54.0464 | -6.4 |
| **14** | 71 | 121.06 | 0.00242 | positive | 934 | C8H9O+ | 121.0653 | -4.8 |
| **15** | 75 | 159.12 | 0.00227 | positive | 756 | C12H15+ | 159.1168 | 3.2 |
| **16** | 76 | 85.03 | 0.00226 | positive | 632 | C4H5O2+ | 85.0284 | 1.6 |
| **17** | 77 | 173.1 | 0.00222 | positive | 442 | C12H13O+ | 173.0961 | 3.9 |
| **18** | 79 | 163.11 | 0.00220 | positive | 512 | C11H15O+ | 163.1117 | -1.7 |
| **19** | 81 | 119.08 | 0.00217 | negative | 227 | C9H11+ | 119.0855 | -5.5 |
| **20** | 83 | 86.03 | 0.00215 | positive | 224 | C3H4NO2+ | 86.0242 | 6.3 |
| **21** | 84 | 138.99 | 0.00214 | positive | 83 | | | |
| **22** | 86 | 229.12 | 0.00206 | negative | 127 | | | |
| **23** | 89 | 80.05 | 0.00203 | positive | 1001 | C5H6N+ | 80.0495 | 0.5 |
| **24** | 92 | 70.07 | 0.00196 | positive | 942 | C4H8N+ | 70.0651 | 4.9 |
| **25** | 93 | 117.03 | 0.00193 | positive | 223 | | | |
| **26** | 95 | 65.05 | 0.00190 | negative | 66 | C5H5+ | 65.0391 | 11.42 |
| **27** | 96 | 92.03 | 0.00189 | negative | 269 | C2H6NO3+ | 92.0348 | -4.2 |
| **28** | 97 | 59.99 | 0.00184 | positive | 72 | | | |
| **29** | 101 | 135.08 | 0.00178 | positive | 762 | C9H11O+ | 135.0804 | -0.4 |
| **30** | 104 | 77.04 | 0.00177 | negative | 2172 | C6H5+ | 77.0386 | 1.4 |
| **31** | 106 | 118.07 | 0.00176 | positive | 595 | C8H8N+ | 118.0657 | 4.9 |
| **32** | 107 | 72.04 | 0.00175 | positive | 385 | C3H6NO+ | 72.0444 | -4.4 |
| **33** | 109 | 97.06 | 0.00175 | positive | 518 | C6H9O+ | 97.0648 | -4.8 |
| **34** | 111 | 127.01 | 0.00174 | negative | 61 | | | |
| **35** | 112 | 127.02 | 0.00174 | positive | 84 | C9H3O+ | 127.0178 | 2.2 |
| **36** | 115 | 174.03 | 0.00171 | positive | 29 | | | |
| **37** | 117 | 287.2 | 0.00168 | positive | 75 | C19H27O2+ | 287.2006 | -0.6 |
| **38** | 118 | 119.07 | 0.00167 | positive | 282 | C5H11O3+ | 119.0703 | -0.3 |
| **39** | 119 | 109.06 | 0.00167 | positive | 809 | C7H9O+ | 109.0648 | -4.8 |
| **40** | 120 | 79.02 | 0.00165 | negative | 729 | C5H3O+ | 79.0178 | 2.2 |
| **41** | 122 | 135.04 | 0.00164 | positive | 680 | | | |
| **42** | 123 | 133.08 | 0.00163 | negative | 189 | | | |
| **43** | 125 | 55.05 | 0.00160 | negative | 1188 | C4H7+ | 55.0542 | -4.2 |
| **44** | 128 | 184.08 | 0.00155 | negative | 113 | | | |
| **45** | 129 | 135.1 | 0.00154 | negative | 128 | C6H15O3+ | 135.1016 | -1.6 |
| **46** | 130 | 284.98 | 0.00153 | positive | 6 | | | |
| **47** | 131 | 69.03 | 0.00151 | positive | 920 | C4H5O+ | 69.0335 | -3.5 |
| **48** | 132 | 162.95 | 0.00150 | negative | 106 | | | |
| **49** | 134 | 119.05 | 0.00143 | positive | 1061 | C8H7O+ | 119.0491 | 0.9 |
| **50** | 136 | 51.03 | 0.00142 | negative | 137 | C4H3+ | 51.0229 | 7.1 |

***Table S2: Monoisotopic mass assignments for top 50 ranked binned neutral loss features.*** *Assignments are tentative and based on mass alone, calculated using ChemCalc[1]. Multiple candidate formulas may exist at a given nominal mass. Assignments should not be interpreted as confirmed structural identifications.*

| Rank | Global rank | m/z | Mean\|SHAP\| | Direction | Present (n) | Formula | exact_da | Δ mda |
|---|---|---|---|---|---|---|---|---|
| **1** | 44 | 208.15 | 0.00319 | positive | 129 | | | |
| **2** | 67 | 71.98 | 0.00259 | positive | 175 | $C2O3$ | 71.9847 | -4.7 |
| **3** | 73 | 73.01 | 0.00240 | negative | 74 | | | |
| **4** | 110 | 77.08 | 0.00174 | positive | 230 | | | |
| **5** | 124 | 63.03 | 0.00162 | positive | 506 | | | |
| **6** | 140 | 73.09 | 0.00139 | positive | 188 | $C4H11N$ | 73.0891 | 0.9 |
| **7** | 175 | 81.98 | 0.00112 | positive | 63 | | | |
| **8** | 197 | 55.99 | 0.00097 | positive | 484 | $C2O2$ | 55.9898 | 0.2 |
| **9** | 204 | 128.98 | 0.00093 | positive | 30 | | | |
| **10** | 208 | 100.05 | 0.00092 | negative | 313 | $C5H8O2$ | 100.0524 | -2.4 |
| **11** | 221 | 208.11 | 0.00086 | positive | 184 | $C12H16O3$ | 208.1099 | 0.1 |
| **12** | 223 | 156.01 | 0.00084 | negative | 245 | | | |
| **13** | 236 | 105.04 | 0.00078 | positive | 156 | | | |
| **14** | 244 | 152.01 | 0.00072 | positive | 242 | $C7H4O4$ | 152.011 | -1 |
| **15** | 251 | 59.04 | 0.00070 | positive | 458 | $C2H5NO$ | 59.0371 | 2.9 |
| **16** | 254 | 64.02 | 0.00069 | positive | 515 | | | |
| **17** | 256 | 107.06 | 0.00068 | positive | 102 | | | |
| **18** | 266 | 63.07 | 0.00065 | positive | 182 | | | |
| **19** | 269 | 54.03 | 0.00065 | positive | 249 | $3xH2O$ | 54.0317 | -1.7 |
| **20** | 271 | 71.10 | 0.00064 | negative | 22 | | | |
| **21** | 276 | 302.28 | 0.00063 | negative | 13 | | | |
| **22** | 289 | 71.01 | 0.00060 | positive | 215 | | | |
| **23** | 300 | 174.01 | 0.00052 | positive | 173 | | | |
| **24** | 315 | 207.05 | 0.00049 | positive | 37 | | | |
| **25** | 323 | 286.09 | 0.00046 | negative | 57 | | | |
| **26** | 328 | 85.02 | 0.00045 | positive | 166 | | | |
| **27** | 329 | 222.09 | 0.00045 | positive | 142 | | | |
| **28** | 337 | 115.11 | 0.00044 | positive | 36 | | | |
| **29** | 342 | 182.05 | 0.00043 | negative | 62 | | | |
| **30** | 343 | 59.07 | 0.00043 | positive | 215 | $C3H9N$ | 59.0735 | -3.5 |
| **31** | 344 | 131.13 | 0.00042 | positive | 87 | | | |
| **32** | 345 | 204.11 | 0.00042 | negative | 49 | | | |
| **33** | 346 | 210.09 | 0.00042 | positive | 167 | | | |
| **34** | 349 | 105.08 | 0.00041 | positive | 209 | | | |
| **35** | 350 | 214.08 | 0.00041 | positive | 171 | | | |
| **36** | 351 | 545.54 | 0.00040 | positive | 9 | | | |
| **37** | 358 | 61.01 | 0.00039 | negative | 105 | | | |
| **38** | 361 | 178.10 | 0.00038 | negative | 230 | | | |
| **39** | 363 | 177.07 | 0.00038 | negative | 84 | | | |
| **40** | 366 | 112.09 | 0.00037 | negative | 204 | $C7H12O$ | 112.0888 | 1.2 |
| **41** | 369 | 132.06 | 0.00037 | positive | 149 | $C9H8O$ | 132.0575 | 2.5 |
| **42** | 370 | 80.99 | 0.00037 | positive | 107 | $NH3+SO2$ | 80.9884 | 1.6 |
| **43** | 372 | 162.05 | 0.00036 | positive | 289 | $C6H10O5$ | 162.0528 | -2.8 |
| **44** | 373 | 82.04 | 0.00036 | negative | 143 | $C5H6O$ | 82.0419 | -1.9 |
| **45** | 379 | 162.01 | 0.00035 | positive | 65 | | | |
| **46** | 382 | 262.23 | 0.00035 | positive | 38 | | | |
| **47** | 385 | 102.00 | 0.00035 | positive | 276 | | | |
| **48** | 386 | 206.13 | 0.00035 | positive | 127 | | | |
| **49** | 389 | 93.07 | 0.00034 | negative | 109 | | | |
| **50** | 390 | 88.05 | 0.00034 | negative | 346 | $C4H8O2$ | 88.0524 | -2.4 |

***Table S3. Model performance across architectures, feature sets, and binning resolutions.*** *Cross-validation and held-out test set performance for all combinations of model architecture, feature set, and binning resolution, sorted by test-set ROC-AUC.*

| Model | Feature sets | Bin resolution | Features (n) | Threshold value | Crossval. Balanced accuracy | Crossval. Precision | Crossval. Recall | Crossval. ROC-AUC | Test Accuracy | Test Balanced accuracy | Test Precision | Test Recall | Test ROC-AUC |
|---|---|---|---|---|---|---|---|---|---|---|---|---|---|
| XGB* | calculated, nloss, fragint | 0.01 | 20,425 | 0.433 | 0.723 | 0.681 | 0.783 | 0.792 | 0.715 | 0.718 | 0.675 | 0.797 | 0.801 |
| XGB | calculated, nloss, fragint | 0.01 | 20,425 | 0.437 | 0.718 | 0.678 | 0.774 | 0.786 | 0.707 | 0.709 | 0.667 | 0.791 | 0.794 |
| XGB | calculated, nloss, frag | 0.01 | 20,425 | 0.440 | 0.717 | 0.681 | 0.766 | 0.785 | 0.712 | 0.714 | 0.674 | 0.787 | 0.793 |
| XGB | calculated, fragint | 0.01 | 10,391 | 0.437 | 0.714 | 0.673 | 0.771 | 0.782 | 0.708 | 0.710 | 0.667 | 0.793 | 0.788 |
| XGB | calculated, nloss, fragint | 0.1 | 12,326 | 0.445 | 0.708 | 0.673 | 0.753 | 0.776 | 0.703 | 0.705 | 0.666 | 0.776 | 0.783 |
| XGB | calculated, nloss, frag | 1 | 1708 | 0.452 | 0.705 | 0.678 | 0.733 | 0.774 | 0.699 | 0.701 | 0.668 | 0.755 | 0.775 |
| XGB | calculated, nloss, fragint | 1 | 1708 | 0.429 | 0.705 | 0.665 | 0.763 | 0.772 | 0.698 | 0.700 | 0.659 | 0.780 | 0.774 |
| RF | calculated, nloss, fragint | 0.01 | 20,425 | 0.461 | 0.705 | 0.678 | 0.725 | 0.775 | 0.701 | 0.702 | 0.674 | 0.740 | 0.774 |
| XGB | calculated, nloss | 0.01 | 10,164 | 0.441 | 0.699 | 0.663 | 0.751 | 0.766 | 0.694 | 0.696 | 0.658 | 0.770 | 0.773 |
| XGB* | calculated | 0.01 | 130 | 0.456 | 0.704 | 0.668 | 0.748 | 0.775 | 0.698 | 0.700 | 0.664 | 0.763 | 0.773 |
| XGB | calculated, dreams | - | 1154 | 0.383 | 0.701 | 0.658 | 0.768 | 0.767 | 0.703 | 0.706 | 0.664 | 0.787 | 0.771 |
| XGB | calculated | - | 130 | 0.450 | 0.698 | 0.664 | 0.737 | 0.769 | 0.695 | 0.697 | 0.664 | 0.752 | 0.769 |
| XGB | nloss, fragint, dreams | 0.01 | 21,319 | 0.413 | 0.686 | 0.651 | 0.728 | 0.748 | 0.689 | 0.691 | 0.660 | 0.741 | 0.758 |
| RF | calculated | - | 130 | 0.454 | 0.694 | 0.665 | 0.725 | 0.763 | 0.686 | 0.688 | 0.658 | 0.733 | 0.756 |
| MLP | calculated, dreams | - | 1154 | 0.429 | 0.691 | 0.651 | 0.753 | 0.755 | 0.683 | 0.684 | 0.661 | 0.710 | 0.752 |
| XGB | fragint, nloss | 0.01 | 20,295 | 0.421 | 0.682 | 0.651 | 0.715 | 0.733 | 0.684 | 0.685 | 0.657 | 0.728 | 0.751 |
| XGB | fragint | 0.01 | 10,261 | 0.409 | 0.678 | 0.638 | 0.737 | 0.727 | 0.676 | 0.678 | 0.641 | 0.756 | 0.744 |
| MLP | calculated | - | 130 | 0.504 | 0.685 | 0.657 | 0.714 | 0.753 | 0.674 | 0.676 | 0.644 | 0.735 | 0.742 |
| RF | fragint | 0.01 | 10,261 | 0.458 | 0.679 | 0.647 | 0.716 | 0.741 | 0.672 | 0.674 | 0.645 | 0.721 | 0.742 |
| RF | frag | 0.01 | 10,261 | 0.438 | 0.676 | 0.640 | 0.731 | 0.733 | 0.664 | 0.665 | 0.635 | 0.720 | 0.729 |
| MLP | calculated, nloss, fragint | 0.01 | 20,425 | 0.356 | 0.672 | 0.633 | 0.735 | 0.727 | 0.521 | 0.506 | 0.886 | 0.014 | 0.729 |
| XGB | fragint | 0.1 | 5760 | 0.429 | 0.666 | 0.628 | 0.728 | 0.719 | 0.662 | 0.664 | 0.626 | 0.751 | 0.727 |
| MLP | fragint | 0.01 | 10,261 | 0.326 | 0.661 | 0.634 | 0.688 | 0.705 | 0.493 | 0.508 | 0.489 | 0.998 | 0.725 |
| XGB | dreams | - | 1024 | 0.363 | 0.659 | 0.618 | 0.736 | 0.709 | 0.661 | 0.663 | 0.625 | 0.750 | 0.720 |
| MLP | dreams | - | 1024 | 0.386 | 0.665 | 0.626 | 0.738 | 0.719 | 0.648 | 0.651 | 0.615 | 0.732 | 0.716 |
| XGB | fragint | 1 | 764 | 0.445 | 0.652 | 0.619 | 0.697 | 0.699 | 0.643 | 0.645 | 0.618 | 0.693 | 0.703 |
| RF | dreams | - | 1024 | 0.442 | 0.654 | 0.619 | 0.706 | 0.704 | 0.649 | 0.651 | 0.619 | 0.720 | 0.699 |
| MLP | nloss, fragint | 0.01 | 20,295 | 0.435 | 0.654 | 0.628 | 0.684 | 0.694 | 0.498 | 0.512 | 0.491 | 0.985 | 0.697 |
| MLP | nloss | 0.01 | 10,034 | 0.416 | 0.628 | 0.607 | 0.633 | 0.663 | 0.613 | 0.614 | 0.590 | 0.662 | 0.664 |
| RF | nloss | 0.01 | 10,034 | 0.455 | 0.614 | 0.586 | 0.656 | 0.643 | 0.609 | 0.610 | 0.588 | 0.643 | 0.656 |
| XGB | nloss | 0.01 | 10,034 | 0.426 | 0.617 | 0.609 | 0.572 | 0.637 | 0.618 | 0.616 | 0.616 | 0.561 | 0.652 |
| XGB | nloss | 0.1 | 6436 | 0.435 | 0.600 | 0.575 | 0.627 | 0.623 | 0.610 | 0.611 | 0.590 | 0.642 | 0.641 |
| XGB | nloss | 1 | 814 | 0.423 | 0.593 | 0.563 | 0.656 | 0.620 | 0.587 | 0.590 | 0.563 | 0.666 | 0.626 |

*hyperparameter optimized version

***Table S4. Calculated spectral feature definitions.*** *Full list of the 153 calculated spectral features. The original 18 Codrean-derived features[2] were expanded to 153 descriptors, of which 130 were retained after removing one member of each feature pair with a pairwise Pearson correlation above 0.95 (see Methods).*

| Feature name | Correlation | Description | Formula |
| --- | --- | --- | --- |
| Entropy_Int [2] | Entropy_mz_Weighted (0.9891)<br>Entropy_Top25pct (0.9542) | Shannon entropy of the normalized intensity distribution. | entropy(y / sum(y)) |
| Entropy_Top3* | Entropy_Top5 (0.9569) | Shannon entropy of the top 3 most intense peaks (normalized). | entropy(top3_y / sum(top3_y)) |
| Entropy_Top5* | Entropy_Top10 (0.9618)<br>Entropy_Top3 (0.9569)<br>BasePeak_Intensity_Fraction (-0.9514) | Shannon entropy of the top 5 most intense peaks (normalized). | entropy(top5_y / sum(top5_y)) |
| Entropy_Top10 | BasePeak_Intensity_Fraction (-0.9646)<br>Entropy_Top5 (0.9618) | Shannon entropy of the top 10 most intense peaks (normalized). | entropy(top10_y / sum(top10_y)) |
| Entropy_Top5pct* | Entropy_Top10pct (0.9613) | Shannon entropy of the top 5% most intense peaks. | entropy(top5pct_y / sum(top5pct_y)) |
| Entropy_Top10pct | Entropy_Top5pct (0.9613) | Shannon entropy of the top 10% most intense peaks. | entropy(top10pct_y / sum(top10pct_y)) |
| Entropy_Top25pct* | Entropy_Int (0.9542) | Shannon entropy of the top 25% most intense peaks. | entropy(top25pct_y / sum(top25pct_y)) |
| Entropy_m/z [2] | | Shannon entropy of the m/z value distribution (normalized). | entropy(x / sum(x)) |
| Entropy_mz_Weighted* | Entropy_Int (0.9891) | Shannon entropy of intensity-weighted m/z values. | entropy((x*y) / sum(x*y)) |
| Spectral_Entropy_Normalized | | Shannon entropy of intensity distribution normalized by log(n_peaks). Range [0,1]. | entropy(y/sum(y)) / log(n_peaks) |
| Spectral_Complexity_Index | | Mean of spectral_entropy_normalized, spectral_flatness, and gini_intensity. | mean([spectral_entropy_normalized, spectral_flatness, gini_intensity]) |
| Spectral_Flatness | | Geometric mean / arithmetic mean of intensities. 0=spiky, ~1=flat. Near-zero peaks filtered (>0.001). Clipped [0,2]. | exp(mean(log(y[y>0.001]))) / mean(y), clipped [0,2] |
| Spectral_Flatness_Weighted | | Spectral flatness scaled by total intensity sum. Clipped [0,50]. | spectral_flatness * sum(y), clipped [0,50] |
| Spectral_Flatness_Log | | Log10 of spectral flatness. Floor at 1e-6. | log10(max(spectral_flatness, 1e-6)) |
| spectral_flatness_bottom50 | | Spectral flatness of the bottom 50% least intense peaks (near-zeros filtered >0.001). Captures noise floor uniformity. Clipped [0,10]. | exp(mean(log(bottom50%[>0.001]))) / mean(bottom50%), clipped [0,10] |
| spectral_flatness_bottom25 | | Spectral flatness of the bottom 25% least intense peaks. Clipped [0,10]. | exp(mean(log(bottom25%[>0.001]))) / mean(bottom25%), clipped [0,10] |
| Spectral_Flatness_Bottom10* | | Spectral flatness of the bottom 10% least intense peaks. Clipped [0,10]. | exp(mean(log(bottom10%[>0.001]))) / mean(bottom10%), clipped [0,10] |
| Gini_Intensity | Gini_mz (0.9608) | Gini coefficient of all normalized intensities. 0=uniform, 1=one dominant peak. | gini_coefficient(y) |
| Gini_Top10pct | | Gini coefficient of the top 10% most intense peaks. | gini_coefficient(top 10% sorted_y) |
| Gini_Top20pct | | Gini coefficient of the top 20% most intense peaks. | gini_coefficient(top 20% sorted_y) |

| | | | |
|---|---|---|---|
| Gini_Bottom10pct | | Gini coefficient of the bottom 10% least intense peaks. | gini_coefficient(bottom 10% sorted_y) |
| Gini_Bottom20pct | | Gini coefficient of the bottom 20% least intense peaks. | gini_coefficient(bottom 20% sorted_y) |
| Gini_mz* | Gini_Intensity (0.9608) | Gini coefficient of intensity-weighted m/z values (x*y). | gini_coefficient(x * y) |
| Intensity_Skewness | | Skewness of the intensity distribution. | scipy.stats.skew(y) |
| Intensity_Kurtosis | | Kurtosis of the intensity distribution. | scipy.stats.kurtosis(y) |
| Intensity_Coef_Variation | | Coefficient of variation: std/mean of intensities. | std(y) / mean(y) |
| High_Low_Intensity_Ratio | | Ratio of intensity above vs below precursor/2. Clamped [0,1000] to handle outliers. | sum(y[x>prec/2]) / sum(y[x<=prec/2]+1e-3), clipped [0,1000] |
| Std_Intensity_Normalized | | Standard deviation of intensities normalized by total intensity sum. | std(y) / sum(y) |
| Autocorrelation_ZeroLag | | Zero-lag autocorrelation of intensity array. Measures energy/self-similarity. | correlate(y, y, mode='full')[n-1] |
| Top_to_Median_Ratio | | Ratio of maximum intensity to median intensity. SNR proxy. Clipped [1,1000]. | max(y) / (median(y) + 1e-12), clipped [1,1000] |
| Second_Peak_Ratio | Top2_Intensity_Gap (-0.9952) | Ratio of second most intense peak to base peak. Measures base peak dominance. Bounded [0,1]. | sorted_y[1] / (sorted_y[0] + 1e-12) |
| Top2_Intensity_Gap* | Second_Peak_Ratio (-0.9952) | Absolute difference between the two most intense peaks. Clipped [0,1]. | sorted_y[0] - sorted_y[1], clipped [0,1] |
| Top3_Int_Sum* | Top5_Int_Sum (0.9633) | Sum of normalized intensities of top 3 most intense peaks. | sum(sorted_y[:3]) |
| Top5_Int_Sum* | Top10_Int_Sum (0.9653)<br>Top3_Int_Sum (0.9633) | Sum of normalized intensities of top 5 most intense peaks. | sum(sorted_y[:5]) |
| Top10_Int_Sum | Top5_Int_Sum (0.9653) | Sum of normalized intensities of top 10 most intense peaks. | sum(sorted_y[:10]) |
| Top25_Int_Sum | | Sum of normalized intensities of top 25% most intense peaks. | sum(sorted_y[:int(0.25*n)]) |
| BasePeak_Intensity_Fraction | Entropy_Top10 (-0.9646)<br>Entropy_Top5 (-0.9514) | Fraction of total intensity carried by the base peak. | max(y) / sum(y) |
| Precursor_Intensity_Fraction | | Fraction of total intensity at the precursor m/z (within 0.5 Da tolerance). | sum(y[\|x-precursor\|<=0.5]) / sum(y) |
| Vicinity_Intensity_Fraction | | Fraction of total intensity within Â±10 Da of the base peak m/z. Clipped [0,1]. | sum(y[\|x-bp\|<=10]) / sum(y), clipped [0,1] |
| Vicinity_Mean_Intensity | | Mean intensity of peaks within Â±10 Da of the base peak m/z. | mean(y[\|x-bp\|<=10]) |
| Num_Fragments_Above30pct_Intensity | | Number of fragments with relative intensity > 30%. | sum(y > 0.30) |
| Num_Fragments_Above50pct_Intensity | | Number of fragments with relative intensity > 50%. | sum(y > 0.50) |
| Num_Fragments_Above75pct_Intensity | | Number of fragments with relative intensity > 75%. | sum(y > 0.75) |
| Ratio Fragments > 10% [2] | | Fraction of all peaks with relative intensity > 10%. | sum(y > 0.10) / n_peaks |
| Ratio Fragments > 20% [2] | | Fraction of all peaks with relative intensity > 20%. | sum(y > 0.20) / n_peaks |
| Peaks_Near_BasePeak | | Number of peaks within Â±10 Da of the base peak m/z. | sum(\|x - base_peak_mz\| <= 10) |

| | | | |
|---|---|---|---|
| Num_Fragments [2] | Fragments_Above_Half_Precursor (0.9841) | Total number of fragment peaks after m/z filtering. | len(x) |
| Num_Local_Maxima_5pct | | Number of local maxima exceeding neighbours by â‰¥5% of max intensity. | count_local_maxima_with_margin(y, rel_diff=0.05) |
| Num_Local_Maxima_10pct | | Number of local maxima exceeding neighbours by â‰¥10% of max intensity. | count_local_maxima_with_margin(y, rel_diff=0.10) |
| Low_Intensity_Peaks_Count | | Number of peaks with relative intensity < 5%. | sum(y < 0.05) |
| Num_Fragments_Lowest10pct_Intensity | | Number of peaks in the bottom 10th percentile of intensity. | sum(y <= percentile(y,10)) |
| Num_Fragments_Lowest5pct_Intensity | | Number of peaks in the bottom 5th percentile of intensity. | sum(y <= percentile(y,5)) |
| Peak_Density | | Peaks per 100 Da of m/z range. Capped at 500. | n_peaks / (max(x)-min(x)) * 100, clipped [0,500] |
| Peak_Density_normalized | | Peak density normalized by precursor m/z. Capped at 5. | Peak_Density / precursor, clipped [0,5] |
| Peak_Density_Above_Half_Precursor | | Density of peaks above half the precursor m/z. Capped [0,10]. | sum(x>prec/2) / max(max(x)-prec/2, 1.0), clipped [0,10] |
| Peak_Density_Low_mz_Normalized | | Peak density in low m/z region (below prec/2), normalized by precursor. Capped [0,1]. | (sum(x<prec/2) / max(prec/2-min(x),1)) / precursor, clipped [0,1] |
| Peak_Density_High_mz_Normalized | | Peak density in high m/z region (above prec/2), normalized by precursor. Capped [0,1]. | (sum(x>prec/2) / max(max(x)-prec/2,1)) / precursor, clipped [0,1] |
| Peak_Density_Weighted_Normalized | | Total intensity per unit m/z range, normalized by precursor. Capped [0,1]. | (sum(y) / (max(x)-min(x))) / precursor, clipped [0,1] |
| Peak_Region_Density | | Number of peaks within Â±50 Da of precursor per 100 Da. | sum(|x-precursor|<=50) / 100 |
| Peak_Region_Density_Normalized | | Peak_Region_Density normalized by precursor m/z. | Peak_Region_Density / precursor |
| Mean_m/z | | Mean m/z of all fragment peaks. | mean(x) |
| Mean_m/z_normalized | Trimmed_Mean_mz_Normalized (0.9858)<br>Median_m/z_normalized (0.9656) | Mean m/z normalized by precursor m/z. | mean(x) / precursor |
| Median_m/z_normalized* | Trimmed_Mean_mz_Normalized (0.9848)<br>Mean_m/z_normalized (0.9656) | Median m/z normalized by precursor m/z. | median(x) / precursor |
| Trimmed_Mean_mz_Normalized* | Mean_m/z_normalized (0.9858)<br>Median_m/z_normalized (0.9848) | Mean m/z of central 80% of peaks (p10-p90), normalized by precursor. Robust to outlier fragments. Clipped [0,1]. | mean(x[p10<=x<=p90]) / precursor, clipped [0,1] |
| m/z_Range | Max_Dist (0.9763) | Difference between highest and lowest fragment m/z. | max(x) - min(x) |
| m/z_Range_normalized | | m/z range normalized by precursor m/z. | (max(x)-min(x)) / precursor |
| Std_m/z* | Mean_Dist (0.9904)<br>75th_Quartile_Dist (0.9681)<br>Fragment_80_Width (0.9670) | Standard deviation of m/z values. | std(x) |
| Base_Peak_mz | | m/z value of the most intense fragment peak. | x[argmax(y)] |
| Intensity_at_Median_mz | | Relative intensity of the peak closest to the median m/z. | y[argmin(|x - median(x)|)] |
| Low_End_Empty_Percent | | Fraction of peaks in the lowest 10% of the m/z range. | sum(x < min(x)+0.1*range) / n |
| High_End_Empty_Percent | | Fraction of peaks in the highest 10% of the m/z range. | sum(x > max(x)-0.1*range) / n |

| | | | |
|---|---|---|---|
| Interquartile_m/z_Range_Normalized | | IQR of m/z values normalized by precursor. | (p75(x)-p25(x)) / precursor |
| mz_Centroid_Skewness | | Skewness of m/z values. | scipy.stats.skew(x) |
| mz_Kurtosis_Weighted | | Kurtosis of m/z values. | scipy.stats.kurtosis(x) |
| Centroid_Offset_From_Precursor | | Intensity-weighted centroid m/z minus precursor m/z. | sum(x*y)/sum(y) - precursor |
| Centroid_m/z_Normalized | | Intensity-weighted centroid m/z normalized by precursor. | sum(x*y)/sum(y) / precursor |
| Intensity_Mass_Correlation | | Pearson correlation between m/z and intensity. | corrcoef(x, y)[0,1] |
| basepeak_to_mean_mz_diff_norm | basepeak_to_median_mz_diff_norm (0.9687) | Difference between base peak m/z and mean m/z, normalized by precursor. | (base_peak_mz - mean(x)) / precursor |
| basepeak_to_median_mz_diff_norm* | basepeak_to_mean_mz_diff_norm (0.9687) | Difference between base peak m/z and median m/z, normalized by precursor. | (base_peak_mz - median(x)) / precursor |
| Min_Dist [2] | | Minimum Euclidean distance of peaks from (mean_m/z, mean_intensity) centroid (raw scale). | min(\|\|[x,y] - centroid\|\|) |
| Max_Dist* [2] | m/z_Range (0.9763) | Maximum Euclidean distance from centroid (raw scale). | max(\|\|[x,y] - centroid\|\|) |
| Mean_Dist [2] | Std_m/z (0.9904)<br>75th_Quartile_Dist (0.9730)<br>50th_Quartile_Dist (0.9656)<br>Fragment_80_Width (0.9583) | Mean Euclidean distance from centroid (raw scale). | mean(\|\|[x,y] - centroid\|\|) |
| std_Dist [2] | | Standard deviation of Euclidean distances from centroid (raw scale). | std(\|\|[x,y] - centroid\|\|) |
| 25th_Quartile_Dist [2] | | 25th percentile of raw Euclidean distances from centroid. | percentile(dists, 25) |
| 50th_Quartile_Dist* [2] | Mean_Dist (0.9656) | Median of raw Euclidean distances from centroid. | percentile(dists, 50) |
| 75th_Quartile_Dist* [2] | Mean_Dist (0.9730)<br>Fragment_80_Width (0.9688)<br>Std_m/z (0.9681) | 75th percentile of raw Euclidean distances from centroid. | percentile(dists, 75) |
| Min_Dist_Norm [2] | | Minimum Euclidean distance from centroid with both axes normalized [0,1]. | min(\|\|[x_norm, y] - centroid_norm\|\|) |
| Max_Dist_Norm [2] | | Maximum normalized Euclidean distance from centroid. | max(\|\|[x_norm, y] - centroid_norm\|\|) |
| Mean_Dist_Norm [2] | | Mean normalized Euclidean distance from centroid. | mean(\|\|[x_norm, y] - centroid_norm\|\|) |
| Std_Dist_Norm [2] | | Std of normalized Euclidean distances from centroid. | std(\|\|[x_norm, y] - centroid_norm\|\|) |
| 25th_Quartile_Dist_Norm [2] | | 25th percentile of normalized distances from centroid. | percentile(dists_norm, 25) |
| 50th_Quartile_Dist_Norm [2] | | Median of normalized distances from centroid. | percentile(dists_norm, 50) |
| 75th_Quartile_Dist_Norm [2] | | 75th percentile of normalized distances from centroid. | percentile(dists_norm, 75) |
| Mean_Peak_Distance | Mass_per_Fragment (0.9929) | Mean consecutive m/z difference between sorted peaks. | mean(diff(x)) |
| Mean_Peak_Distance_normalized | Mean_10_Smallest_Gaps_Normalized (0.9877)<br>Mean_5_Smallest_Gaps_Normalized (0.9589) | Mean consecutive m/z difference normalized by precursor. | mean(diff(x)) / precursor |

| | | | |
|---|---|---|---|
| Median_Peak_Distance_Normalized | | Median consecutive m/z difference normalized by precursor. | median(diff(x)) / precursor |
| Std_Peak_Distance_Normalized | | Std of consecutive m/z differences normalized by precursor. | std(diff(x)) / precursor |
| Peak_Distance_CV_Normalized | | CV of consecutive m/z differences. Clipped [0,20]. | std(diff(x)) / mean(diff(x)), clipped [0,20] |
| Min_Peak_Distance_Normalized | P01_Peak_Distance_Normalized (0.9995)<br>P05_Peak_Distance_Normalized (0.9888) | Minimum consecutive m/z gap normalized by precursor. | min(diff(x)) / precursor |
| Max_Peak_Distance_Normalized | Largest_Gap_Normalized (1) | Maximum consecutive m/z gap normalized by precursor. | max(diff(x)) / precursor |
| P01_Peak_Distance_Normalized* | Min_Peak_Distance_Normalized (0.9995)<br>P05_Peak_Distance_Normalized (0.9930) | 1st percentile of consecutive m/z gaps normalized by precursor. Robust minimum gap. Clipped [0,1]. | percentile(diff(x),1) / precursor, clipped [0,1] |
| P05_Peak_Distance_Normalized | P01_Peak_Distance_Normalized (0.9930)<br>Min_Peak_Distance_Normalized (0.9888) | 5th percentile of consecutive m/z gaps normalized by precursor. Clipped [0,1]. | percentile(diff(x),5) / precursor, clipped [0,1] |
| Mean_5_Smallest_Gaps_Normalized | Mean_10_Smallest_Gaps_Normalized (0.9658)<br>Mean_Peak_Distance_normalized (0.9589) | Mean of the 5 smallest consecutive m/z gaps, normalized by precursor. Local density proxy. Clipped [0,1]. | mean(5 smallest diff(x)) / precursor, clipped [0,1] |
| Mean_10_Smallest_Gaps_Normalized* | Mean_Peak_Distance_normalized (0.9877)<br>Mean_5_Smallest_Gaps_Normalized (0.9658) | Mean of the 10 smallest consecutive m/z gaps, normalized by precursor. Clipped [0,1]. | mean(10 smallest diff(x)) / precursor, clipped [0,1] |
| Fraction_Gaps_Below_Resolution | | Fraction of consecutive m/z gaps < 0.05 Da. Proxy for near-unresolved peak pairs. | sum(diff(x) < 0.05) / len(diff(x)) |
| Large_Gap_Fraction | | Fraction of consecutive gaps larger than 10% of total m/z range. | sum(diff(x)/range > 0.1) / len(diff(x)) |
| Largest_Gap_Normalized* | Max_Peak_Distance_Normalized (1) | Largest consecutive m/z gap normalized by precursor. Clipped [0,1]. | max(diff(x)) / precursor, clipped [0,1] |
| Largest_Gap_Absolute* | StDev_m/z difference (0.9512) | Largest consecutive m/z gap in Da. | max(diff(x)) |
| Coverage_Gap_Gini | | Gini coefficient of range-normalized consecutive gaps. High=uneven spacing. | gini_coefficient(diff(x) / range) |
| StDev_m/z difference [2] | Largest_Gap_Absolute (0.9512) | Standard deviation of consecutive m/z differences. | std(diff(x)) |
| Fragment_80_Width* | 75th_Quartile_Dist (0.9688)<br>Std_m/z (0.9670)<br>Mean_Dist (0.9583) | 80% central range of fragment m/z: p90 - p10. | percentile(x,90) - percentile(x,10) |
| Mass_per_Fragment* | Mean_Peak_Distance (0.9929) | m/z range divided by number of peaks. Average space per fragment. | mz_range / n_peaks |
| Int_Balance [2] | | Difference in total intensity below vs above 20% of m/z range. | sum(y[x<threshold]) - sum(y[x>=threshold]) |
| Left_Right_Balance | | Normalized intensity difference left vs right of median m/z. | (sum(y[x<=med]) - sum(y[x>med])) / total |

| | | | |
|---|---|---|---|
| Fragmentation_Balance_Index | | Normalized intensity difference above vs below precursor/2. | (sum(y[x>prec/2]) - sum(y[x<=prec/2])) / sum(y) |
| Fragmentation_Spread | | Standard deviation of m/z values normalized by precursor. | std(x) / precursor |
| Fragmentation_Equilibrium_Index | | 1 - \|Fragmentation_Balance_Index\|. 1=perfectly balanced. | 1 - abs(Fragmentation_Balance_Index) |
| Base_Peak_Skew_LeftRight | | Normalized intensity difference right vs left of base peak m/z. | (sum(y[x>bp]) - sum(y[x<bp])) / total |
| Base_Peak_LeftRight_Ratio | | Ratio of intensity right to left of base peak. Clamped [0,1000]. | sum(y[x>bp]) / (sum(y[x<bp])+1e-3), clipped [0,1000] |
| Base_Peak_Asymmetry_Index | | Absolute normalized intensity difference on each side of base peak. | \|sum(y[x>bp]) - sum(y[x<bp])\| / total |
| Base_Peak_Skew_MassWeighted | | Mass-weighted skewness around base peak, normalized by precursor. | sum((x-bp)*y) / sum(y) / precursor |
| Base_Peak_Skew_IntensityWeighted | | Intensity-weighted mean m/z minus base peak m/z, normalized by m/z range. | (sum(x*y)/sum(y) - bp) / (max(x)-min(x)) |
| High_mz_Intensity_Center | | Intensity-weighted centroid of high m/z region (above prec/2), normalized. | sum(x*y[x>prec/2]) / sum(y[x>prec/2]) / precursor |
| basepeak_to_mean_mz_diff_norm | basepeak_to_median_mz_diff_norm (0.9687) | Difference between base peak m/z and mean m/z, normalized by precursor. | (bp - mean(x)) / precursor |
| Precursor_Peak_Present | | Binary: 1 if a peak within 0.5 Da of precursor m/z exists. | any(\|x - precursor\| <= 0.5) |
| Precursor-BasePeak_Diff | | Difference between precursor m/z and base peak m/z. | precursor - base_peak_mz |
| BasePeak/Precursor_Ratio | | Ratio of base peak m/z to precursor m/z. | base_peak_mz / precursor |
| Fragments_Above_Half_Precursor | Num_Fragments (0.9841) | Count of fragment peaks above half the precursor m/z. | sum(x > precursor/2) |
| Fragments_Above_Half_Precursor_Ratio | Fragments_Mass_Balance (-0.972) | Fraction of peaks above half the precursor m/z. | sum(x > prec/2) / n_peaks |
| Fragments_Above_0.25Precursor_Ratio | | Fraction of peaks above 25% of precursor m/z. | sum(x > 0.25*prec) / n_peaks |
| Fragments_Above_0.75Precursor_Ratio | | Fraction of peaks above 75% of precursor m/z. | sum(x > 0.75*prec) / n_peaks |
| Fragments_Mass_Balance | Fragments_Above_Half_Precursor_Ratio (-0.972) | Normalized difference between total m/z below vs above precursor/2. | (sum(x[x<=prec/2]) - sum(x[x>prec/2])) / sum(x) |
| Mass_per_Fragment_Above_5pct | | Precursor mass divided by number of fragments with intensity >= 5%. | precursor / sum(y >= 0.05) |
| Mass_per_Fragment_Above_10pct | | Precursor mass divided by number of fragments with intensity >= 10%. | precursor / sum(y >= 0.10) |
| Intensity_Decay_Slope | | Slope of linear regression of intensity on m/z. Clamped [-10,10]. | LinearRegression(x, y).coef_[0], clipped [-10,10] |
| Intensity_Rank_Slope | | Slope of linear regression of sorted intensities on rank [0,1]. Clipped [0,2]. | LinearRegression(rank, sorted_y_asc).coef_[0], clipped [0,2] |
| Intensity_Rank_Intercept | | Intercept of linear regression of sorted intensities on rank. Clipped [-1,1]. | LinearRegression(rank, sorted_y_asc).intercept_, clipped [-1,1] |
| Intensity_Rank_Curvature | | MSE of residuals from the rank-intensity linear fit. Measures non-linearity. Clipped [0,1]. | mean((sorted_y_asc - predicted_linear)^2), clipped [0,1] |
| Mass_Diff_Cluster_Count | | Number of 1 Da bins (0-200 Da) containing more than one pairwise fragment mass difference. Counts recurring neutral loss patterns. | sum(histogram(pairwise_diffs, bins=1Da) > 1) |
| Mass_Diff_Cluster_Count_HighRes | | Same as Mass_Diff_Cluster_Count at 0.1 Da bin resolution. | sum(histogram(pairwise_diffs, bins=0.1Da) > 1) |

| | | |
|---|---|---|
| Mass_Diff_Recurrent_Mean | Mean value of recurring mass difference bin centers. | mean(bin_centers[hist>1]) |
| Mass_Diff_Recurrent_Std | Standard deviation of recurring mass difference bin centers. | std(bin_centers[hist>1]) |
| Isotopic_Cluster_Present | Binary: 1 if any recurring mass difference is between 0.9-1.1 Da (isotope spacing). | any(0.9 < recurring_diffs < 1.1) |
| Mass_Diff_Cluster_Weighted | Intensity-weighted sum of recurring mass difference histogram bins. Clipped [0,10000]. | sum(weighted_hist[weighted_hist>0]), clipped [0,10000] |
| mz_Cluster_Count | Number of m/z clusters using 5 Da window (peaks grouped within 5 Da). | simple_cluster_count(x, window=5) |
| mz_Cluster_Count_2 | Number of m/z clusters using 2 Da window. | simple_cluster_count(x, window=2) |
| mz_Cluster_Count_10 | Number of m/z clusters using 10 Da window. | simple_cluster_count(x, window=10) |
| Carbon_Isotopes_Detected_Binary | Binary: whether any carbon isotope peak pairs (~1.00335 Da) were detected within 2000 ppm tolerance. | detect_isotope_clusters(x, ppm=2000, delta=1.00335)[0] |
| Carbon_Isotopes_Detected_Count | Count of detected carbon isotope peak pairs. | detect_isotope_clusters(x, ppm=2000, delta=1.00335)[1] |
| Dot_Product [2] | Sum of m/z Ã— intensity products. Capped at 50000. | sum(x * y), clipped [0,50000] |
| Mean_Int [2] | Mean of all normalized intensities. | mean(y) |
| StDev_Int [2] | Standard deviation of normalized intensities. | std(y) |
| Sum_Int [2] | Sum of all normalized intensities. Capped at 100. | sum(y), clipped [0,100] |

* deleted features due to exceeding 0.95 correlation

***Table S5. External input datasets.*** *Overview of the external experimental datasets used to evaluate model performance beyond the training and test sets, including number of spectra, matrix type and instrument platform.*

| Name | Spectra (n) | System | Measured at | Matrix | Note |
| --- | ---: | --- | --- | --- | --- |
| Train set | 53,220 | Mixed | | Library | Origin: MBEU, MoNA, MassSpecGym |
| Test set | 14,076 | Mixed | | Library | Origin: MBEU, MoNA, MassSpecGym |
| Excluded set | 47,575 | Mixed | | Library | Origin: MBEU and MoNA, but present in the SIRIUS training data |
| NIST | 46625 | Mixed | | Library | |
| GNPS | 384,906 | Mixed | | Library | |
| Codrean [2] | 1,023 | Orbitrap | KWR | Standards | [2] |
| Standards VU | 85 | timsTOF | VU | Standards | Standard selection from the VU. |
| Effluent | 6,223 | Orbitrap | KWR | Waste water | NTS of effluent from a waste water treatment in the Netherlands. |
| Tubing leachates | 130 | Orbitrap | KWR | Ultrapure water | PVC leachates in demineralized water. |
| Surface water | 2,313 | Q-TOF | VU | Surface water | NTS of a diverse selection of surface water samples taken at Svalbard (sea, lake, glacier water). |
| Stormwater | 3,626 | Q-TOF | VU | Storm water | NTS of Swedish stormwater. |
| Stormwater | 16,626 | timsTOF | VU | Storm water | NTS of Swedish stormwater. |
| Transformation products | 2,805 | timsTOF | VU | Waste water | NTS of transformation products at a waste water treatment plant in the Netherlands. |
| Plastic leachates | 4,308 | timsTOF | VU | Water | Pristine plastic leachates in water |
| Spiked influent | 7,281 | timsTOF | VU | Waste water | Influent spiked with VU standards. |
| Spiked tap water | 1,751 | timsTOF | VU | Tap water | Tap water spiked with VU standards. |

### Method S1 - SIRIUS configuration

All $MS^2$ spectra were exported to MGF format, with each spectrum assigned a unique feature identifier alongside the precursor mass and fragment ions. SIRIUS v6.3.3 was used for all annotation tasks, with default settings except for the following modifications. The fallback adduct was set to $[M+H]^+$ and all available structure databases were selected for candidate search, with PubChem as fallback. The element filter was configured to include H, C, N, O, F, P, and I as fixed elements, with B, Cl, Br, Se, S, and Si set to autodetect. The predict properties score threshold was disabled, ensuring that candidate structures were proposed for all ten molecular formula candidates rather than terminating the search early upon a high-confidence formula match. For each spectrum where SIRIUS returned a candidate whose first-block InChIKey matched the known structure of the query compound, the following output descriptors were extracted: Tanimoto similarity to the true molecular fingerprint, fragmentation tree score, explained intensity, candidate rank, and formula rank. Spectra for which no returned candidate matched the true structure were assigned no descriptor values and were classified as not annotatable by default.

### Method S2 - Hyperparameter configuration and optimization

Initial fixed hyperparameters for RF and XGBoost were applied across all feature set combinations to enable direct comparison prior to optimization. RF models used 500 estimators, unconstrained tree depth, and balanced class weighting. XGBoost models were trained with 800 estimators, a maximum tree depth of 6, a learning rate of 0.05, a subsample rate of 0.8, a column subsampling rate of 0.8 per tree, and a binary logistic objective with histogram-based tree construction.

Hyperparameter optimization was performed for the two best-performing XGBoost configurations: the calculated features model and the combined calculated, neutral loss, and fragment intensity model. Optimization used the Tree-structured Parzen Estimator sampler implemented in Optuna, with 10-fold GroupKFold cross-validation balanced accuracy as the objective. The search space covered number of estimators (500-6,000), maximum tree depth (4-8), learning rate (0.003-0.15, log scale), subsample rate (0.6-1.0), column subsampling rate (0.5-1.0), and minimum child weight (1-5). For the calculated features model, 50 trials were evaluated. For the combined model, which contains approximately 20,000 features, the column subsampling range was widened to 0.2-0.8 and the minimum child weight upper bound raised to 10 to improve regularization of the sparse bin features, and 5-fold cross-validation was used for computational efficiency during the search, with the final model subsequently re-evaluated using the standard 10-fold procedure. In both cases, the optimized configuration was adopted only if it improved cross-validation balanced accuracy over the fixed-parameter baseline. The resulting optimized configurations were used for all subsequent analyses, including SHAP-based feature importance analysis, predicted annotatability score generation, and application to external library and experimental datasets.

MLP architecture selection was performed via a small grid search prior to full training. For feature sets involving only calculated features or DreaMS embeddings, four architectures were evaluated: two-layer networks with hidden dimensions [128, 64] at dropout rates of 0.3 and 0.5, a three-layer network [256, 128, 64] with dropout 0.3, and a shallow network [64, 32] with dropout 0.3. For larger feature sets incorporating binned fragment features intensities or binned neutral loss features, four alternative architectures were evaluated including deeper networks with hidden dimensions [512, 128, 64] and [1024, 256, 64]. All architectures used batch normalisation and ReLU activations between layers, an Adam optimiser with learning rate 1×10-3 and weight decay 1×10-4, and a ReduceLROnPlateau learning rate scheduler. Each configuration was trained for 15 epochs on an 80% training split and evaluated on the corresponding 20% validation split, both partitioned by InChIKey. The configuration achieving the highest validation ROC-AUC was selected for full training up to 75 epochs, with early stopping based on validation AUC with a patience of 10 epochs. Prior to MLP training, continuous input features were standardized using a QuantileTransformer mapping each feature distribution to a standard normal distribution, fitted on the training portion of each split and applied to the validation and test portions. Binary features were excluded from scaling. The classification threshold was selected using the Youden J statistic on the validation set and applied directly to the test set.
